# Ecological memory generates transient dynamics that bias empirical estimates of demographic parameters

**DOI:** 10.64898/2026.11.25.769264

**Authors:** William Jia-Ang Ou, Catherine Laver, Seth Perez, Rachel M. Germain

**Author notes:** **Data and code accessibility:** All data and code will be deposited in Zenodo upon acceptance.

## Abstract

Density-dependent regulation is central to population dynamics, yet classic competition models largely assume that populations respond only to current density. In many organisms, however, the mechanisms through which density modifies growth, such as resource depletion or (bio)chemical conditioning, can persist across multiple generations, creating a form of ecological memory. Here we introduce the *η*-Ricker model, which extends the classic Ricker competition model by replacing current density with a history-weighted crowding state that decays backwards in time, and we test it against a multi-generation competition experiment between two *Tribolium* beetle species. Analytically, we show that, in contrast to classical delay–density-dependent models where delays destabilise populations, ecological memory stabilises the equilibrium by raising the chaos onset threshold. The memory parameter also rescales equilibrium densities but leaves feasibility conditions unchanged, while introducing novel transient behaviour. Fitting the model to experimental data, the *η*-Ricker substantially outperforms the classic Ricker, which by ignoring memory leads to biased estimates of intrinsic growth rates, competitive effects, and the extent of stabilising niche differences. Taken together, our study provides a relatively simple model that allows ecological memory to be inferred from data and shows how it can be dynamically consequential.

## Introduction

Through their activities, organisms can modify their environment in ways that persist beyond their own lifetimes (Odling-Smee et al., 1996; Sultan, 2015). For instance, beaver dams can persist for decades after construction, quinones released by flour beetles remain in the environment after the beetles themselves are gone (Sokoloff, 1972), and anthropogenic materials such as plastic waste can accumulate over multiple generations. Because the degree of environmental modification is typically proportional to the abundance of the organisms that produce it, these environmentally mediated effects contribute to the density dependence that regulates population growth. Consequently, current density often serves as an effective proxy for fitness-affecting environmental conditions. However, when a modified environment outlasts its producers and affects individuals that arrive later, the correspondence between current density and environmental conditions breaks down. In this way, population growth comes to depend on the history of densities rather than on current density alone. The influence of past conditions on future dynamics, or “ecological memory” (Ogle et al., 2015; Peterson, 2002), therefore challenges the memoryless assumption of classic demographic models (Khalighi et al., 2022).

Time delays are widely considered to destabilise populations, such that omitting them from models can lead to erroneous inferences about the mechanisms underlying population regulation. Hutchinson (1948) was among the first to speculate about the effects of time delays on the stability of the classic logistic growth model; May (1973, 1974) later expanded and derived conditions under which delays destabilise populations. In addition to these theoretical examinations, Turchin (1990) showed using insect population data that ignoring time delays may lead one to falsely conclude that natural populations lack density-dependent regulation. However, this work has focused almost entirely on single populations, and little has been done to show how delays affect the dynamics of interacting species (Khalighi et al., 2022). Instead, models without time delays remain prevalent in community ecology and form the backbone of modern coexistence theory (Chesson, 2000), which has been, and continues to be, used to predict the outcomes of competition in both experimental and natural ecological communities (Adler et al., 2026). Thus, an open question is whether time delays alter competition outcomes, and whether ignoring them in our models could bias what we infer from data.

There are two general approaches to incorporating time delays into population dynamic models, distinguished by how explicitly the environmental states that mediate the delay are treated. One is to model the relevant environmental variables explicitly, allowing environmental states to possess dynamics of their own and potentially operate on timescales distinct from those of the populations that modify them (Beckage et al., 2009; Innes et al., 2025). Because the duration of any organism-induced environmental modification is determined by the dynamics of the environment itself (e.g., turnover, degradation, or replenishment rates), explicitly modelling these variables allows delayed feedbacks to emerge naturally. However, the environmental variables relevant to population growth are often difficult to identify or measure, making it challenging to connect empirical data with environment-explicit models. For example, environmental modifications may take the form of changes in microbial communities (Ke et al., 2021), chemical compounds in the substrate such as metabolites (Joop et al., 2014), or atmospheric compounds such as volatiles (Graham et al., 2024), all of which are effectively invisible without specialised equipment or can be easily missed without expert knowledge about the biology of the system (Adler et al., 2026; Sakarchi & Germain, 2024).

An alternative approach is to exploit the fact that densities contain information about otherwise unobserved environmental states. This idea underlies many classic population dynamic models (e.g., Lotka–Volterra), in which the effects of species-modified biotic and/or abiotic environments are absorbed into phenomenological parameters that capture net competitive effects (or interactions in general). Consequently, population densities feed back directly onto themselves or onto other species, even when the underlying mechanisms could be mediated by indirect environmental pathways. This is why the density-dependent term in logistic growth has been aptly described as “environmental resistance” despite the relevant environmental variables being unspecified (Chapman, 1928; Gause, 1934). Under certain assumptions (Koffel et al., 2021; MacArthur, 1970; Meszéna et al., 2006), this simplification may be inconsequential if one is interested only in long-term population outcomes. However, by collapsing all historical states into contemporary densities, these models assume that present densities alone determine future growth. To relax this assumption, explicit time delays can be incorporated into the feedback between density and demography.

Here, we introduce the *η*-Ricker model, a modified Ricker model (Ricker, 1954) in which a memory parameter accounts for the influence of historical states on population growth. The model arose from finding that classic models without time delays poorly captured dynamics in our *Tribolium* competition experiments, an issue likely more widespread than typically appreciated. In *Tribolium*, interspecific interactions are driven primarily by interference competition, such as cannibalism and the suppression of oviposition (Park, 1948, 1954; Park et al., 1965). Because resource conditioning alters these interference mechanisms (Bullock et al., 2020; Flinn & Campbell, 2012; Hughes, 1982; Park, 1935; Pointer et al., 2021), its effects can carry across generations, providing a direct biological basis for why time delays, and hence ecological memory, should matter even in this well-studied system. We develop the model analytically before confronting it with data, so methods and results are presented together within each part rather than separately. In the following, we introduce the model, analyse its equilibrium and stability conditions, compare its performance against the classic Ricker with experimental data, and discuss the implications.

## Model description

The *η*-Ricker model

We begin with the general discrete-time Ricker model (Ricker, 1954) with *S* interacting species,

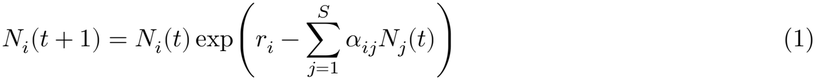

where *N*_*i*_ and *r*_*i*_ are the density and intrinsic growth rate of species *i*, and *α*_*ij*_ is the per-capita effect of species *j* on *i*. For theoretical analysis, we make the standard positivity assumption where *r*_*i*_, *α*_*ij*_ > 0, which implies that species persist in monoculture and interact competitively. This model has been studied extensively theoretically (May & Oster, 1976; Stone, 1993), successfully applied to *Tribolium* population experiments with non-overlapping generations (Dallas et al., 2019; Melbourne & Hastings, 2008), and used to predict competition outcomes (Dallas et al., 2020; Johnson et al., 2024). In particular, the model is well-known for its ability to generate endogenous population oscillations and deterministic chaos, specifically when *r* > 2 (May & Oster, 1976). Like its continuous-time Lotka–Volterra counterpart, the conditions for stable coexistence in the multispecies Ricker model require that niche differences exceed fitness differences (Dallas et al., 2021; Luís et al., 2011). An implicit assumption of Equation 1 is that density dependence acts only within a single interval of time. Growth over the interval from *t* to *t* + 1, 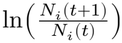, depends only on the densities present at the start of that interval through ∑_*j*_ *α*_*ij*_*N*_*j*_(*t*), and densities from earlier intervals have no influence. To relax this assumption and incorporate the influence of historical states, we replace the density variable in the feedback term with a new state variable *C*_*i*_(*t*), the history-weighted crowding state of species *i*, and couple it to the growth equation:

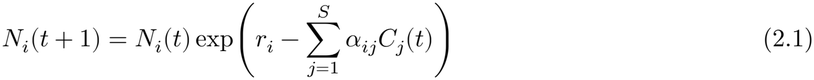

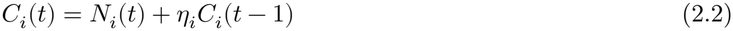

The variable *C*_*i*_ equals the current density of species *i* plus a fraction *η*_*i*_ retained from its previous state, so the influence of past densities declines exponentially backwards in time. By expanding the recursion of Equation 2.2, 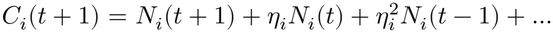, one can see how the contribution of past densities to *C*_*i*_ decreases the further back in time they occur. Because *η*_*i*_ enters the model as a parameter, it can be estimated directly from density data alongside *r*_*i*_ and *α*_*ij*_. We assume *η*_*i*_ ∈ [0, 1) and therefore, this parameter can be interpreted as a measure of the retention of historical states (i.e., ecological memory): when *η*_*i*_ = 0, *C*_*i*_(*t*) = *N*_*i*_(*t*) meaning that historical states have no influence and the model reduces exactly to the classic Ricker (Equation 1). Conversely, in the limit as *η*_*i*_ → 1, all past densities contribute equally and the crowding state accumulates without bound given that *N*_*i*_(*t*) > 0. Equation 2 is written as the *S*-species generalisation of what we refer to as the *η*-Ricker model. For simplicity and alignment with our experimental data, we will consider only the two species case of the model in the following sections. Specifically, we consider competition between two *Tribolium* beetle species, *T. confusum* (B; “Black” variant) and *T. castaneum* (J; “JAP” variant). We present the model first, then the experiment. Our equations take the form:

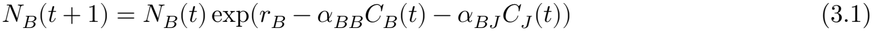

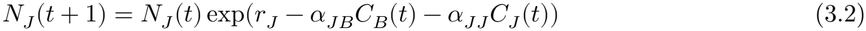

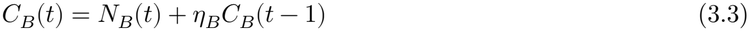

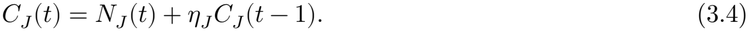

## Model analysis

### Equilibrium condition

At equilibrium, 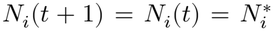 and 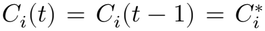. Substituting these conditions into Equations 3.1–3.4 and rearranging yields:

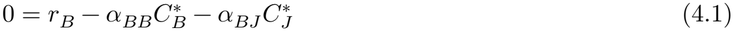

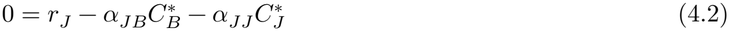

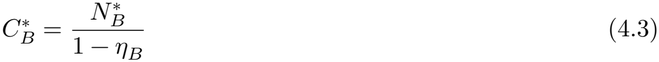

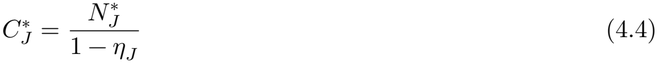

Then, substituting Equations 4.3–4.4 into Equations 4.1–4.2 expresses the zero net growth isoclines (ZNGIs) in terms of equilibrium densities in *N*_*B*_–*N*_*J*_ state space:

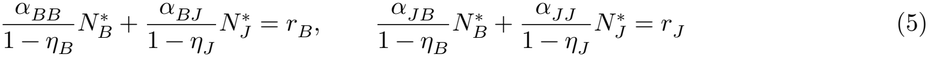

Note that *η*_*j*_ rescales the *j*-th column of the community matrix by 1/(1 − *η*_*j*_), amplifying the effective competitive pressure exerted by species *j* in proportion to its memory. This makes sense intuitively because growth depends not only on current densities but also past densities. Solving Equation 5 for 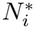 yields the equilibrium densities:

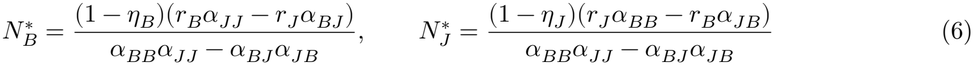

Because we assume *η*_*i*_ ∈ [0, 1), the factor (1 − *η*_*i*_) is strictly positive and cannot change the sign of 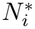. The feasibility condition 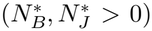 therefore depends solely on *α* and *r*. Thus, ecological memory rescales equilibrium densities but does not alter the qualitative outcome of competition (e.g., exclusion, coexistence, or priority effects; Appendix).

### Stability condition

As shown above, the feasibility conditions depend only on *α* and *r* and are unaffected by *η*. We next ask whether the memory parameter *η* affects the dynamic stability of the equilibrium and the transient dynamics leading up to it. Specifically, how does *η* affect the conditions under which the equilibrium loses stability to periodic oscillations or chaos (May & Oster, 1976), and the manner in which small perturbations around a stable equilibrium decay?

Local stability was determined by linearising the system around the feasible equilibrium and examining the eigenvalues of the Jacobian. The equilibrium is stable when all eigenvalues satisfy |*λ*| < 1. Because the full system is four-dimensional, its 4 × 4 Jacobian yields a quartic characteristic polynomial, whose roots (the eigenvalues) have no simple closed form. As such, the general stability conditions can be algebraically cumbersome, so we present them in the Appendix. In the main text we instead assume symmetry between the two species (*r*_*B*_ = *r*_*J*_ = *r, η*_*B*_ = *η*_*J*_ = *η, α*_*BB*_ = *α*_*JJ*_ = *α, α*_*BJ*_ = *α*_*JB*_ = *β*), which gives 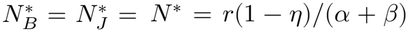 from Equation 6. Under this symmetry, a change of basis diagonalises the 4 × 4 Jacobian into two independent 2 × 2 blocks (Appendix), and the stability of the system is determined by the less stable block. Letting *x* = *αN*^*^ and *y* = *βN*^*^, the Jacobian of that block is:

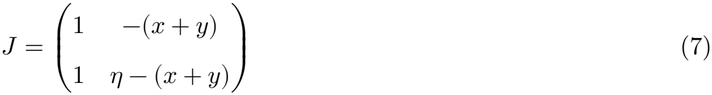

with characteristic polynomial:

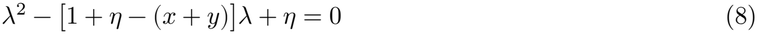

#### Dynamic stability

In discrete-time, an equilibrium loses stability through a period-doubling bifurcation when an eigenvalue of its Jacobian *λ* equals −1. Setting *λ* = −1 in Equation 8 and substituting the equilibrium condition *x* + *y* = (*α* + *β*)*N*^*^ = *r*(1 − *η*) gives a critical intrinsic growth rate *r*_*c*_,

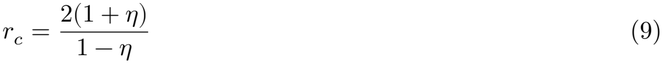

that marks the boundary between stable and unstable dynamics. When *r* < *r*_*c*_, the equilibrium is stable, whereas when *r* > *r*_*c*_ it loses stability and the system never settles to a fixed point. At *η* = 0 this recovers the classic Ricker threshold *r*_*c*_ = 2 (May & Oster, 1976). For *η* > 0 the threshold *r*_*c*_ increases monotonically and diverges as *η* → 1 (Fig. 1A–B). This analysis indicates that ecological memory is stabilising, raising the critical intrinsic growth rate *r*_*c*_ at which the system enters a chaotic regime, in contrast to classical delay–density-dependent models where delays destabilise populations (Hutchinson, 1948; May, 1973). This opposite conclusion follows from the difference in how historical densities affect current growth. Classical delay models regulate growth by density at a single fixed lag, and this sharp delayed response drives the overshoot that destabilises populations. The *η*-Ricker instead regulates growth through a history-weighted average over all past densities, so abrupt changes in abundance are smoothed out rather than fed back in full. This averaging dampens the overcompensation that drives oscillations and chaos, raising *r*_*c*_.

**Figure 1.**
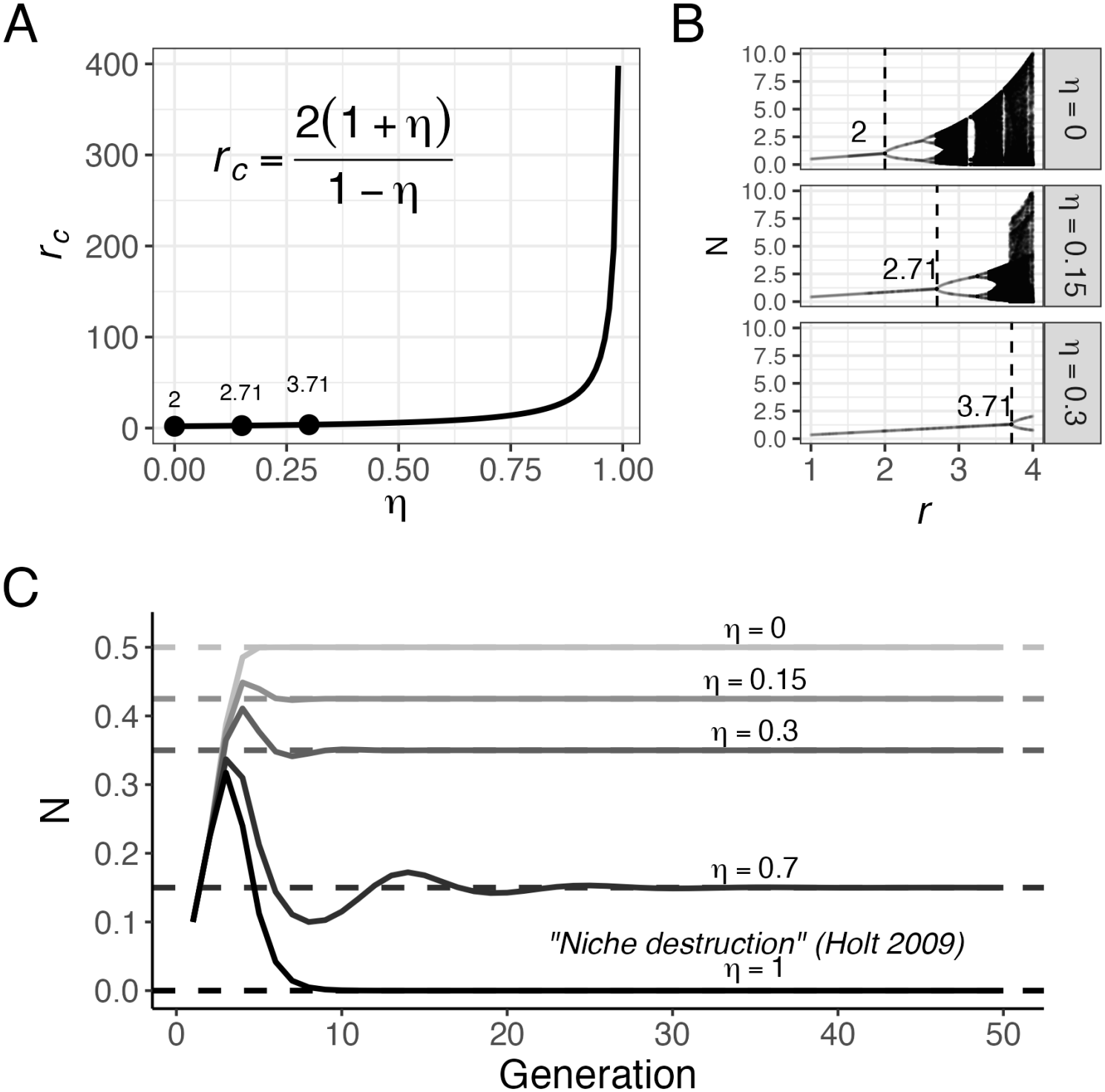
Stability and transient dynamics of the *η*-Ricker model. Panel (A) shows the critical value of intrinsic growth rate *r*_*c*_ above which the equilibrium loses stability to persistent oscillations as a function of ecological memory *η*. Panel (B) shows bifurcation diagrams with different values of *η* on different facets and confirms the instability threshold predicted in (A). Simulated population dynamics in Panel (C) show how *η* generates transient spiral oscillations and slows the rate of convergence to equilibrium (dashed horizontal line). In the special case where *η* = 1, the species can invade but cannot persist. Other parameters were held constant at *α* = *β* = 1 for panels A–C and *r* = 1 for C.

#### Transient dynamics

Within the stable regime (*r* < *r*_*c*_), *η* also shapes the manner in which the system approaches equilibrium. At *η* = 0, Equation 8 reduces to *λ*(*λ* − (1 − *r*)) = 0, yielding eigenvalues: 0 and 1 − *r*. For *r* > 1, the eigenvalue 1 − *r* is real and negative, producing sign-alternating transients that flip above and below the equilibrium each generation but cycling is never observed. By contrast, if 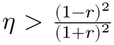 the discriminant [1 + *η* − *r*(1 − *η*)]^2^ − 4*η* in Equation 8 becomes negative, yielding complex eigenvalues with magnitude 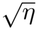 and a qualitatively distinct spiralling approach to equilibrium (Strogatz, 2014) rather than sign-alternating oscillations (Fig. S1; Appendix). Because 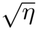 increases towards 1 as *η* → 1, the rate of transient decay decreases monotonically with *η*, so higher memory means the system takes longer to settle. Ecological memory therefore introduces a distinct class of transient dynamics with slower convergence as *η* increases (Fig. 1C).

We provide a full derivation of the stability condition in the Appendix and also show that relaxing the symmetry assumption does not qualitatively change the effect of *η* on stability.

## Experimental methods

We conducted a multi-generation competition experiment with *T. confusum* (*B*) and *T. castaneum* (*J*), two flour beetle species with a well-documented competitive interaction (Costantino et al., 1997; Park, 1954). The experiment was originally designed to study how spatial structure influences coexistence (authors, unpublished manuscript), but the observed population dynamics showed unanticipated fluctuations that led us to hypothesise that delayed density dependence may be contributing. To evaluate this, we focus here on only the well-mixed treatment, in which spatial structure is experimentally removed, isolating the effects of ecological memory from spatial processes. Specifically, each replicate consisted of 10 acrylic boxes (AMAC 530C; hereafter “patches”) arranged in a linear array, with 3.2 mm holes between adjacent patches to permit dispersal. Each patch was provisioned with 20 g of 95% organic wheat flour and 5% baker’s yeast mixture (10 patches × 20 g = 200 g per landscape; hereafter “flour”) pre-sterilised at 50°C. Acetate strips were placed between patches to restrict movement to a single dispersal day. Pilot trials indicated that this period was sufficient for beetles to traverse approximately two boxes. To remove spatial structure and approximate a well-mixed community, patch positions within the array were randomly reassigned each generation. Shuffling in this way artificially inflates the effective dispersal rate, which allows us to aggregate densities across all 10 patches and model population dynamics at the landscape-scale.

Replicates were initiated by placing 100 adults of each species from stock populations into separate containers with 100 g of fresh flour for two days to oviposit. The resulting egg-infested flour was partitioned equally across the 10 patches (10 g per species per patch = 20 g per patch). Following initiation, we imposed a 46-day non-overlapping life cycle: 45 days of egg-to-adult development, followed by one day of dispersal and oviposition, then adult census. Because *Tribolium* complete egg-to-adult development in approximately 30 days at 30°C (Pointer et al., 2021), the imposed 45-day development time provided ample time for individuals to reach adulthood, mate, and oviposit.

At each census, adults were removed by sifting over a 710 *µ*m sieve, enumerated, and discarded rather than returned to their patches. To initiate the next generation, we retained approximately 14 g of the soiled, egg-infested flour in each patch and topped it off with 6 g of fresh flour. Because sifting leaves only eggs in the retained flour and *Tribolium* eggs hatch within three to five days (Fedina & Lewis, 2008; Pointer et al., 2021), any eggs present at census were necessarily laid in the current generation, ensuring that generations did not overlap. Moreover, retaining a fraction of the soiled flour together with fresh flour allowed any chemical or physical modifications to the resource to carry over to the next generation, while replenishing the resource enough for the population to persist. Note that although our protocol also produces non-overlapping generations, it differs from standard *Tribolium* protocols (Olazcuaga et al., 2026) by allowing resource conditioning to persist across generations, rather than resetting the resource each generation through adult transfer to fresh media for oviposition.

The experiment ran for six complete generations with 15 replicates, two of which were lost to experimental error after the G3 census and so contribute three fewer growth transitions than the rest, giving 69 growth transitions in total. All replicates were retained for analysis. All beetles were kept at 30°C and 55% relative humidity in a growth chamber.

## Statistical methods and data analysis

We fit Equations 3.1–3.4 to per-capita growth rates, *g*_*i*_(*t*) = ln[*N*_*i*_(*t* + 1)/*N*_*i*_(*t*)], using Bayesian inference in Stan (Stan Development Team, 2023) via the `cmdstanr` package (Gabry et al., 2022) in R. Densities were aggregated across all 10 patches within a replicate and a buffer of 1 was added before log-transformation (two replicates of species *J* went extinct in Generation 5). The crowding state *C*_*i*_ (Equations 3.3–3.4) was initialised to zero at the start of each replicate and propagated forward through each time series. Growth rates were modelled as *g*_*i*_(*t*) ~ Normal(*µ*_*i*_(*t*), *σ*_*i*_), where *µ*_*i*_(*t*) is the predicted growth rate from Equations 3.1–3.2 and *σ*_*i*_ is a species-specific process error. Each replicate is an independent time series founded by beetles originating from the same stock population, so we allowed every demographic parameter (i.e., *r*_*i*_, *α*_*ij*_, *η*_*i*_) to vary by replicate while process error *σ*_*i*_ was assumed to be common across replicates. Throughout, we refer to the estimate for a given replicate as replicate-level, and to the mean and standard deviation of their distribution as the among-replicate mean and standard deviation.

Generation 0 differs from all subsequent generations by construction because founding adults oviposited in separate containers for two days before the egg-infested flour was distributed to patches, so the founders never occupied the patches and the flour entering the experiment carried very minimal conditioning. Consistent with this, growth from generation 0 to 1 was lower than expected, likely reflecting acclimation to the experimental habitat. We therefore treated generation 0 as an experimental burn-in period and began model fitting at generation 1, where initialising *C*_*i*_ at zero correctly represents the first cohort reared in the experimental patches.

Based on prior knowledge that *Tribolium* beetles are fast-growing competitors, we assigned weakly informative priors that are biologically realistic. The prior on *η* is symmetric about 0.5 and therefore does not favour any particular degree of carry-over:

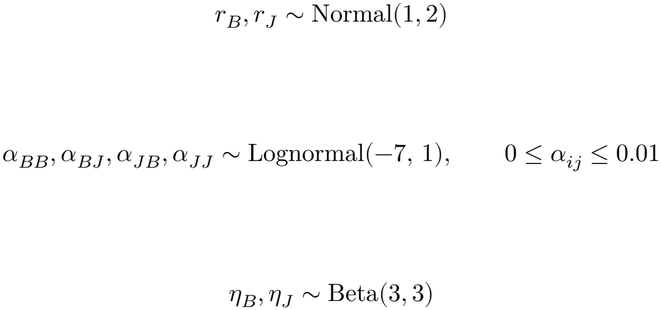

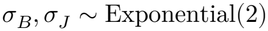

We allowed parameters to vary among replicates with standard deviation *τ*. We used weakly informative priors for *τ*, chosen to reflect the scale and units of each parameter:

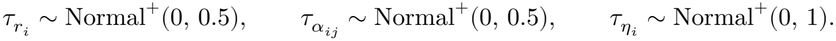

Because the classic Ricker (Equation 1) is a special case with *η* = 0, we fit it under the same likelihood and priors for comparison. All models were fit with four chains, 1500 warm-up iterations, and 2000 samples per chain (8000 posterior draws total), with `adapt_delta = 0.99` to minimise divergent transitions. Model fit was assessed using leave-one-census-out cross-validation (Vehtari et al., 2017), where a held-out unit is the pair of growth rates (one per species) observed at a single transition, and by the Pearson correlation between observed and predicted growth rates.

Long-term competition outcomes were predicted with proper error propagation by computing equilibrium densities (Equation 6) and niche and fitness difference for each posterior draw of demographic parameters. Following (Chesson & Kuang, 2008) and writing the mutual invasion conditions of Equations 3.1–3.2 in the standard form gives the niche overlap *ρ* and fitness ratio *κ*_*J*_ /*κ*_*B*_ between the two competing species where,

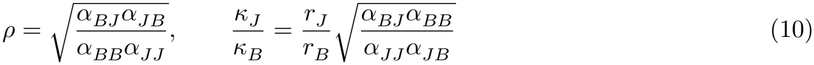

such that the two species coexist when *ρ* < *κ*_*J*_ /*κ*_*B*_ < 1/*ρ*. Note that *η* does not appear in Equation 10, as memory simply rescales equilibrium densities and generates novel transient dynamics (see Model analysis) but leaves the invasion conditions unchanged (Equation 6), so the Ricker and *η*-Ricker models map into the same space and are directly comparable. We report these quantities on the logarithmic scale, as the niche difference − ln *ρ* and the fitness difference ln(*κ*_*J*_ /*κ*_*B*_) (Wan et al., 2025; Yamamichi et al., 2022), which makes the coexistence boundaries straight lines on the coexistence biplot and places the four qualitative competitive outcomes (*i*.*e*., J excludes B, coexistence, B excludes J, priority effects) in symmetric regions.

Because we modelled intrinsic growth rate *r* with Gaussian priors, their posterior distributions can include negative values. A draw with *r*_*i*_ < 0 implies that species *i* goes extinct even in the absence of its heterospecific competitor, and the log fitness difference is then undefined. We excluded such draws from the coexistence analysis and report their occurrence in the Supplementary material.

## Experimental results

The *η*-Ricker substantially outperformed the classic Ricker in both out-of-sample predictive accuracy (ΔELPD = 67.3, SE = 12.4) and the association between observed and predicted growth rates (*ρ* = 0.778 [90% CI: 0.709, 0.827] vs. *ρ* = 0.166 [90% CI: 0.023, 0.302]; Fig. 3). The Ricker’s poor fit stemmed from its inability to capture population fluctuations (Figs. 2–3), causing it to systematically miss extreme growth rates, both positive and negative (Fig. 3). This performance gap extended to predictions of long-term outcomes: the *η*-Ricker predicted coexistence in 96% of posterior draws, compared to only 33% under the Ricker (Table 1; Fig. 5). The Ricker additionally predicted single-species extinction (i.e., *r* < 0) in 8.1% and 0.3% of posterior draws for species J and B, respectively (Fig. S4).

**Table 1.**
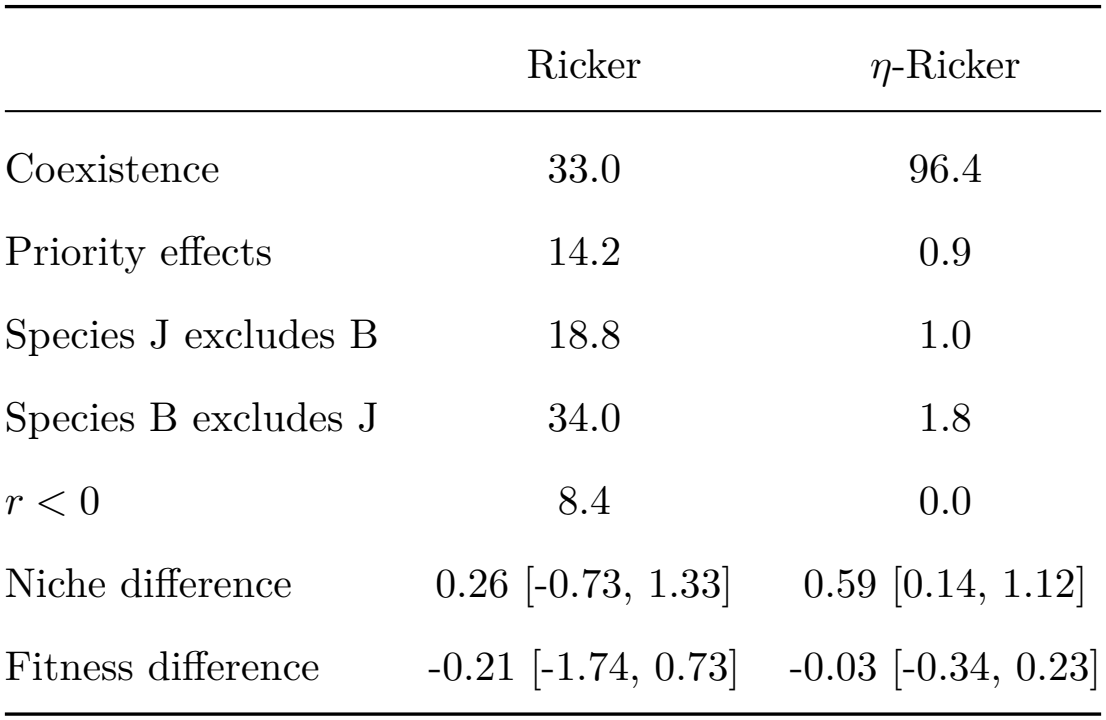
Long-term qualitative outcome of competition under each fitted model. The first five rows are percentages of posterior draws, while niche and fitness differences are posterior medians with 90% credible intervals.

|  | Ricker | *η*-Ricker |
|---|---|---|
| Coexistence | 33.0 | 96.4 |
| Priority effects | 14.2 | 0.9 |
| Species J excludes B | 18.8 | 1.0 |
| Species B excludes J | 34.0 | 1.8 |
| *r* < 0 | 8.4 | 0.0 |
| Niche difference | 0.26 [-0.73, 1.33] | 0.59 [0.14, 1.12] |
| Fitness difference | -0.21 [-1.74, 0.73] | -0.03 [-0.34, 0.23] |

**Figure 2.**
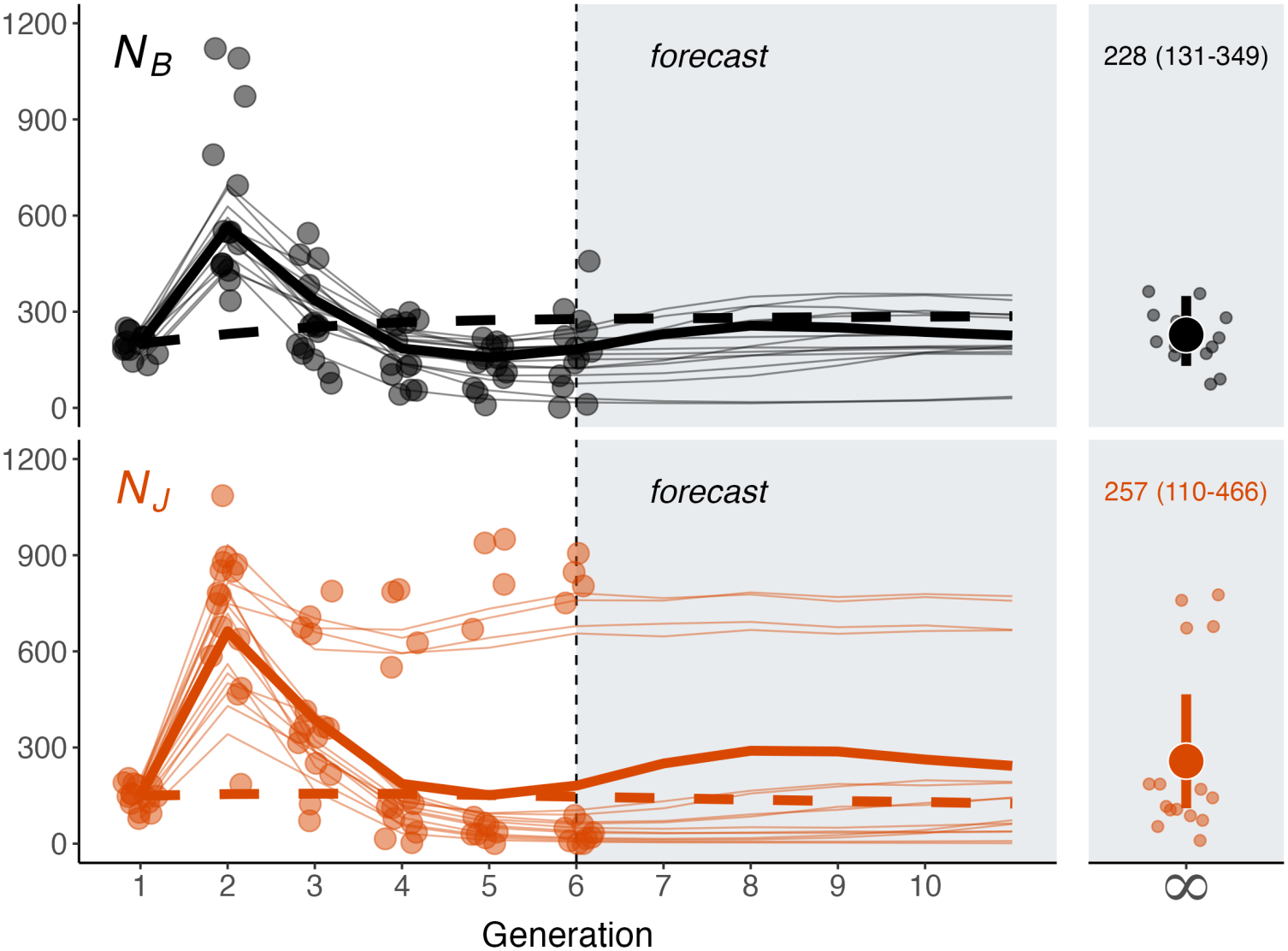
Observed and predicted population dynamics. Experimental time-series data (points) with predictions from the fitted deterministic model. Thin lines show the median trajectory of each replicate (n = 15), simulated from its replicate-level parameter estimates. Thick lines show posterior median trajectories simulated from the among-replicate mean parameters for the Ricker (dashed) and *η*-Ricker (solid) models. The shaded region beyond generation 6 marks projected trajectories. Equilibrium density 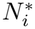 (Generation = ∞) was computed using Equation 6, with small points indicating the median of the replicate-level posterior draws, and large points and error bars showing the median and 90% CI of the among-replicate posteriors.

**Figure 3.**
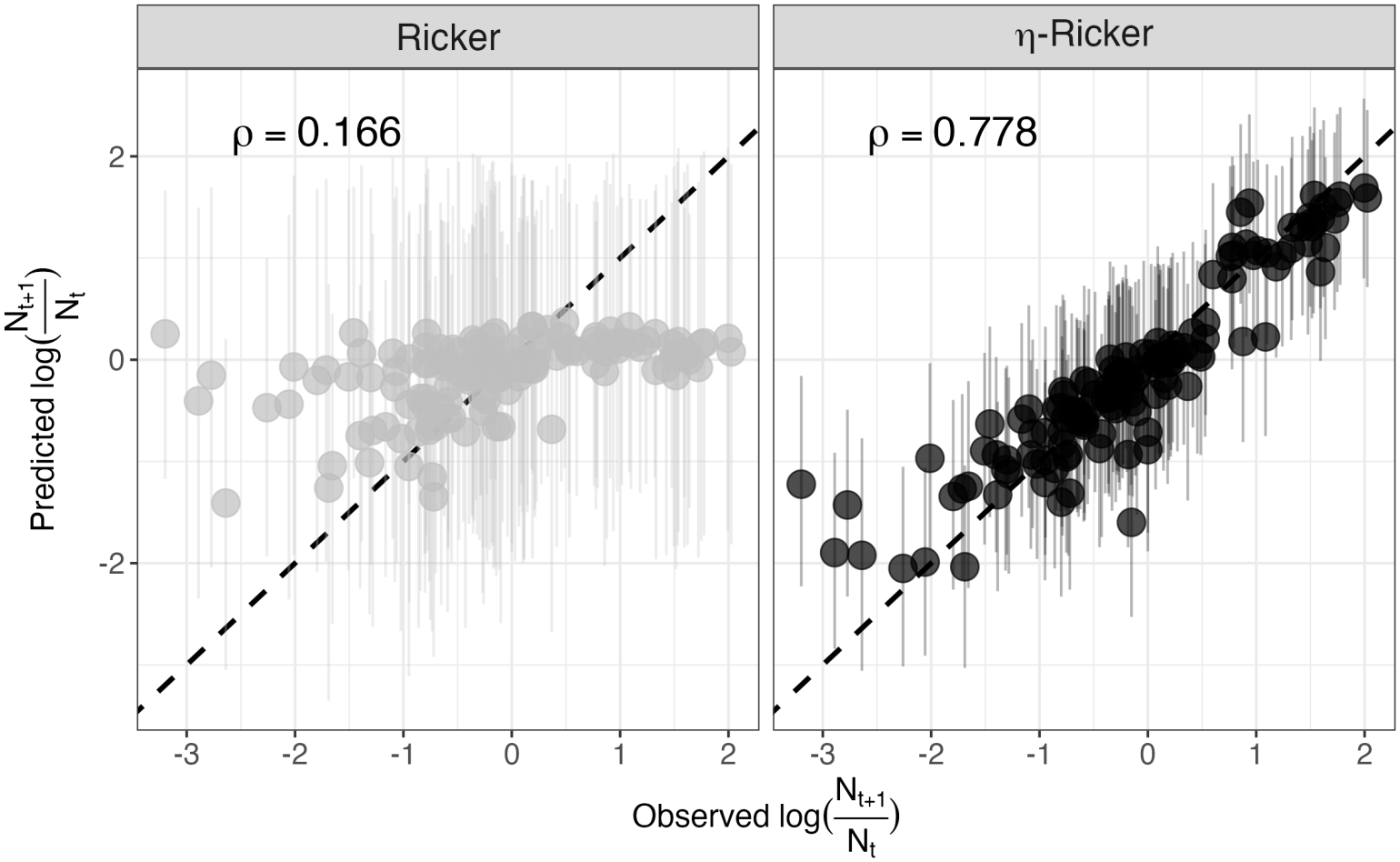
Predictive accuracy of Ricker models. Points show the posterior median predicted growth rate for each observation with error bars showing 90% intervals. Predictions are drawn from the posterior predictive distribution. Pearson correlation *ρ* between observed and predicted values is computed at each posterior draw. The median posterior correlation coefficient *ρ* is 0.166 [90% CI: 0.023, 0.302] and 0.778 [90% CI: 0.709, 0.827] for the Ricker and *η*-Ricker model respectively. Dashed lines indicate the 1:1 line where observed = predicted.

This discrepancy in fit was driven by differences in parameter estimates. Under the *η*-Ricker, relatively strong ecological memory was detected in both species (*η*_*B*_ = 0.51 [90% CI: 0.31, 0.68]; *η*_*J*_ = 0.60 [90% CI: 0.38, 0.78]; Fig. 4C), indicating that the model captured the carry-over effects induced by the conditioned-flour design and that past densities contributed substantially to current population growth. Conversely, by ignoring past densities, the classic Ricker greatly underestimated intrinsic growth rates (hence the negative values in Fig. S4): posterior medians were lower by 1.11 for *r*_*B*_ and 1.83 for *r*_*J*_, with non-overlapping credible intervals (Fig. 4B). The Ricker also systematically underestimated all competition coefficients *α*_*ij*_ relative to the *η*-Ricker, although their credible intervals overlapped (Fig. 4A). These biases propagated to long-term competition outcomes where the Ricker could not resolve the sign of either the niche difference (ND_Ricker_ = 0.26 [90% CI: −0.73, 1.33] vs. ND_*η*-Ricker_ = 0.59 [90% CI: 0.14, 1.12]) or the fitness difference (FD_Ricker_ = −0.21 [90% CI: −1.74, 0.73] vs. FD_*η*-Ricker_ = −0.03 [90% CI: −0.34, 0.24]; Fig. 5). A further 8.4% of Ricker draws could not be placed in this space at all, because a negative intrinsic growth rate leaves the fitness ratio undefined.

**Figure 4.**
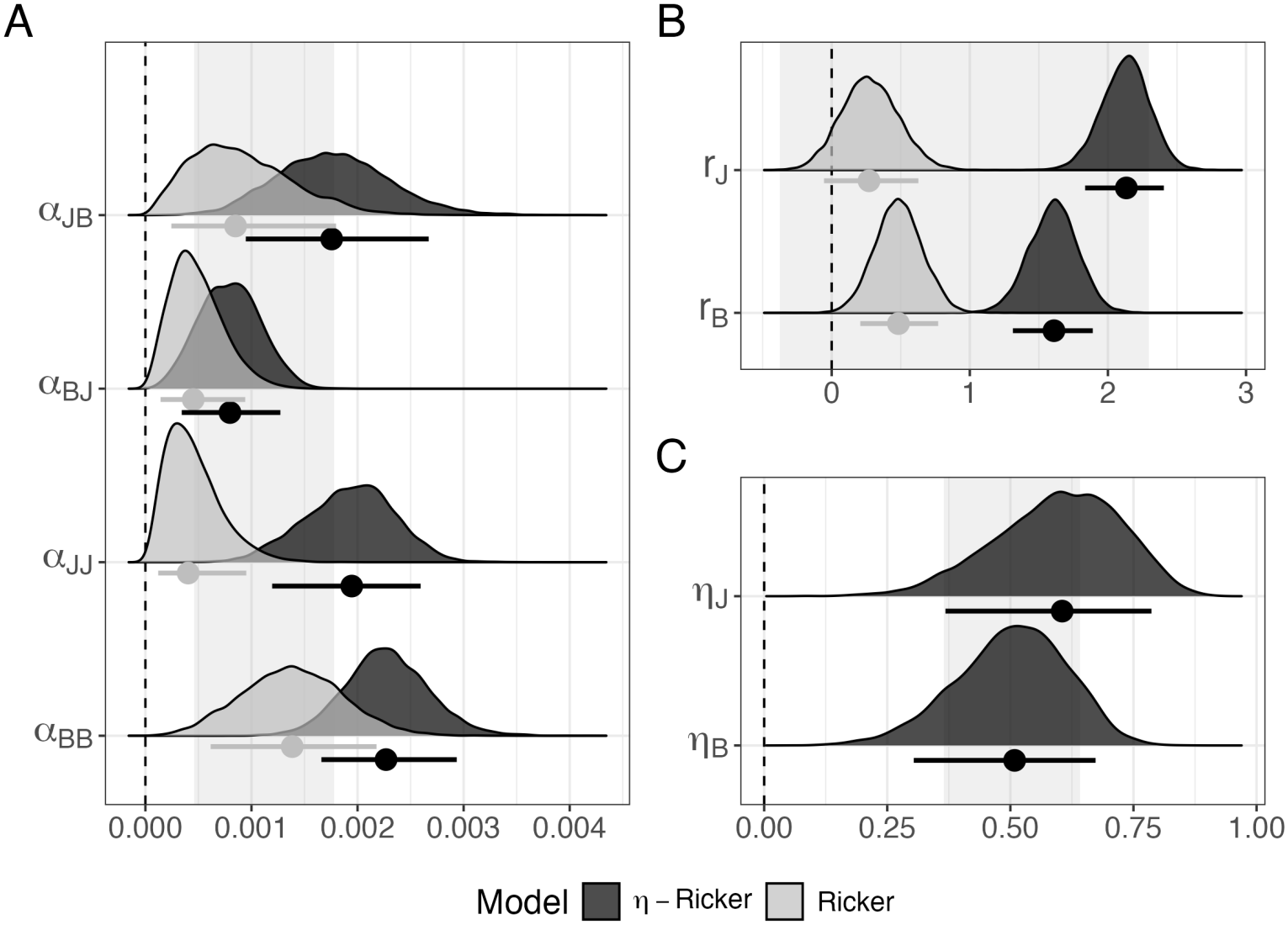
Posterior distribution of parameter estimates from Ricker models. Panels (A), (B), and (C) show the posterior distribution of competition coefficients *α*_*ij*_, intrinsic growth rates *r*_*i*_, and memory retention *η*_*i*_, respectively. Estimates of the *η*-Ricker are in dark grey while those of the Ricker are in light grey. Points indicate posterior median and error bars are 90% credible intervals. Shaded grey region indicates the interquartile range of the prior distribution (see Methods). Dashed vertical lines mark zero.

**Figure 5.**
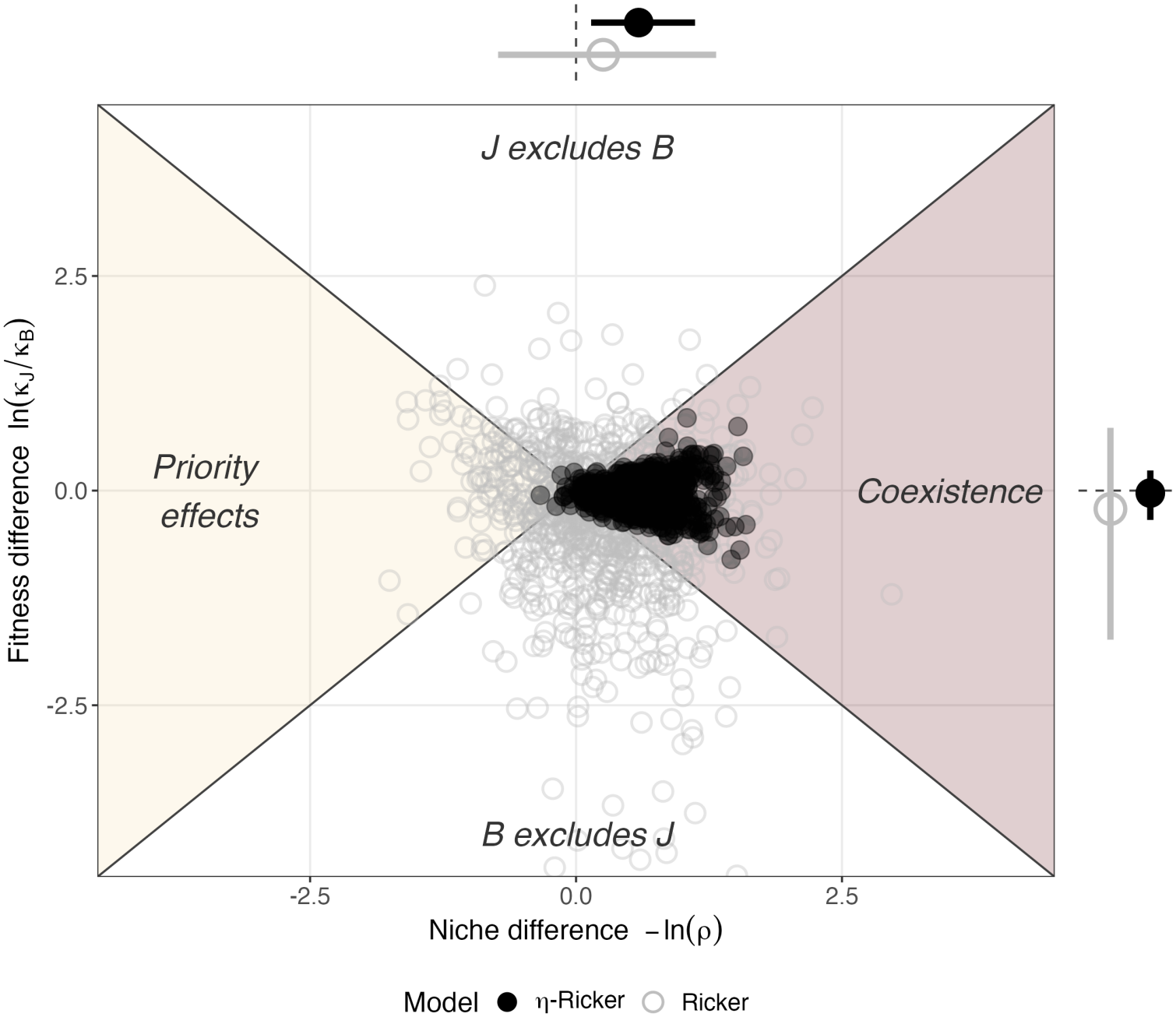
Ignoring ecological memory distorts estimates of niche and fitness differences. Points show the posterior distribution of niche and fitness differences. Each point corresponds to the niche and fitness differences of a single posterior draw, computed from Equation 10. A total of 1000 subsamples from the posterior distribution of each fitted model are plotted to minimise clutter, with *η*-Ricker in black and Ricker in grey. Solid lines are the mutual invasion boundaries, which divide the plane into four qualitative competition outcomes: species J competitively excludes B, species coexist (red), B excludes J, and priority effects (cream). Because the invasion conditions do not contain *η*, both models occupy the same plane and are directly comparable. Marginal panels above and to the right show the posterior median and 90% credible interval of niche and fitness differences, respectively. Draws for which either intrinsic growth rate is negative have no defined fitness ratio and are omitted; this removes 8.4% of Ricker draws and none of the *η*-Ricker draws (see Fig. S4).

The hierarchical structure of our Bayesian model also revealed variation among replicate populations. Four replicates of species J (replicates 3, 8, 9, and 10) remained at high density throughout the experiment (Fig. 2). Although every interval overlapped the among-replicate distribution, the replicate-level estimates for these four were noticeably lower for *η*_*J*_, with smaller reductions in the competition coefficients acting on species J (Fig. S3). Their dynamics were nonetheless well captured by the model, with every replicate exhibiting transient spiral oscillations and the elevated densities following from their lower *η*_*J*_ as indicated by Equation 6 (Fig. 1C). These replicates thus differed from the rest in degree and not in kind.

Overall, these results suggest that assuming no ecological memory (*η* = 0) substantially biases inference about competition outcomes, primarily by misestimating the intrinsic growth rate *r* in the presence of transient fluctuations.

## Discussion

In this study, we introduced a modified Ricker model that incorporates the influence of historical states and showed analytically and experimentally that it differs meaningfully from the classic Ricker. In light of our findings, we discuss the effects of ecological memory on population dynamics, describe possible biological mechanisms that may generate them, assess the generality of our findings, and outline limitations and opportunities for future work.

### Demographic consequences of ecological memory

A novel feature introduced by ecological memory (*η* > 0) is the appearance of spiral transients, in which populations converge to equilibrium along a spiralling trajectory (Figs. 1C, S1) with complex eigenvalues (Appendix). This contrasts with the sign-alternating convergence of the classic Ricker, where real negative eigenvalues (−1 < *λ* < 0) cause perturbations to alternate in sign every generation. Because spiralling dynamics have no analogue in the classic Ricker, fitting it to data generated by such dynamics forces the model to compensate elsewhere, resulting in systematically biased parameter estimates and inaccurate predictions of competitive outcomes (Figs. 2–5). The most striking bias is in estimates of intrinsic growth rate *r*. When fitting the Ricker, the posterior distributions of *r*_*B*_ and *r*_*J*_ both included negative values (Fig. 4B), implying that some posterior draws predict extinction even in the absence of competitors. This bias likely arises because during the spiral approach to equilibrium, populations can undergo consecutive periods of negative growth before recovering (Fig. 2), a pattern the Ricker can only accommodate by pushing *r* towards negative values (Figs. 3, 4B). In addition, ecological memory raises the instability threshold (Fig. 1A–B), such that values of *r* > 2 no longer necessarily generate sustained oscillations, which may explain why species *J* reaches a stable equilibrium despite *r*_*J*_ > 2 under the *η*-Ricker. Together, these differences in instability threshold and transient dynamics may account for the substantial discrepancy in estimates of *r*_*J*_, which included negative values under the Ricker but exceeded 2 under the *η*-Ricker (Fig. 4B).

Although the ecological memory parameter, *η*, reduces equilibrium densities in the same direction as increased competition *α* (Equation 6), the two are not equivalent. While both lower equilibrium densities, they have fundamentally different effects on transient dynamics and stability (Equations 8–9). This distinction is evident in the estimates of competition coefficients: if *η* and competition were interchangeable, setting *η* = 0 should cause *α* to compensate and inflate, but model fits show the opposite, with the Ricker systematically estimating lower *α*_*ij*_ values (Fig. 4A) as well as overall competitive effects (Fig. S2). Underestimating both intrinsic growth rates and competition coefficients explains why the Ricker predicted a lower probability of coexistence (Fig. 5), where the reduction in coexistence stems not from competitive exclusion but the inability of species to persist even in the absence of interspecific competitors. Taken together, ignoring ecological memory can yield spurious parameter estimates and misleading ecological inferences.

### Biological mechanisms of ecological memory

What biological mechanisms could generate the dynamics observed in our experiment? It is known that flour conditioned by *Tribolium* has demographic consequences (Park, 1935; Sonleitner, 1961). Beyond resource depletion and waste accumulation, conditioning involves the release of diverse chemical compounds and pheromones whose effects scale with population density and conditioning time (Arnaud et al., 2002; Duehl et al., 2011; Joop et al., 2014). In particular, conditioned flour can affect rates of oviposition (Sonleitner, 1961), egg cannibalism (Flinn & Campbell, 2012), and accelerate larval development (Bullock et al., 2020). Critically, these effects can be species-specific, such that interspecific interactions are mediated through flour conditioning (Bullock et al., 2020), providing a direct mechanistic basis for the cross-species memory terms in our model (Equations 3.3–3.4).

By retaining a fraction of soiled flour after each census, our experimental design ensures these chemical legacies carry forward to future generations, creating a physical substrate for ecological memory to operate. These mechanisms also make spiral transients biologically interpretable: following a density overshoot, conditioning intensifies and suppresses growth; as densities decline, fresh flour progressively dilutes accumulated chemicals and relieves inhibition. Retaining a fixed fraction of soiled flour makes such carry-over possible, but it alone does not fix the value of *η*, which also depends on how persistent the conditioning is and how strongly the beetles respond to it.

This last point may explain the replicate-level variation found in our experiment (Fig. S3), as both conditioning and the response to it are known to vary among conspecifics (Boake & Wade, 1984; Hughes, 1982) and can evolve within a few generations (Joop et al., 2014). Replicate populations founded from a common stock could therefore still come to differ in how strongly they condition their environment, or respond to it. Together, these observations suggest that *η* is not merely a statistical correction but a biologically meaningful quantity, reflecting the joint outcome of how organisms modify their environment and how they respond to those modifications. Future work could manipulate the fraction of soiled flour retained to test whether estimated values of *η* shift predictably, and to explore how both intra- and interspecific ecological memory shape population dynamics.

### Connection to other systems and models

Although we used *Tribolium* beetles as a proof-of-concept, the processes described here are likely relevant to many other systems. In particular, flour conditioning by *Tribolium* is phenomenologically very similar to plant-soil feedbacks, where plants modify soil states that persist through time and subsequently feed back on plant demography. In both cases, the environmental state (e.g., flour or soil state) is generated by organisms, decays over time (e.g., due to diffusion), and influences future population growth. Consequently, the *η*-Ricker model is closely related to plant-soil feedback models (e.g., Bever, 1994; Bever et al., 1997; Ke et al., 2025; Ke & Wan, 2020), as well as broader consumer-resource frameworks (Koffel et al., 2021; MacArthur, 1970), which explicitly track environmental variables modified by growing populations. The primary distinction lies in the interpretation of the variables rather than the mathematics. Plant-soil feedback and consumer-resource models track environmental states explicitly, whereas the *η*-Ricker uses historical population density as a proxy for unobserved environmental modification.

### Future directions and considerations

Several limitations should be considered when interpreting our results. First, from a theoretical perspective, our formulation represents only one possible way ecological memory can enter population dynamics. In the *η*-Ricker model, species interactions are mediated strictly through the crowding state (*C*). In principle, however, crowding states could also interact with one another, for example if chemical compounds produced by different species neutralise or amplify each other’s effects on target species (*e*.*g*., allelochemicals and their neutralising factors). Similarly, population growth need not be solely mediated by *C*s and could also depend directly on current densities (e.g., ∑ *α*_*ij*_*C*_*j*_(*t*)+∑ *γ*_*ij*_*N*_*j*_(*t*)), allowing current densities to influence per-capita growth independently of historical densities. Under these alternative formulations, the equilibrium density of species *i* could depend on both its own memory parameter (*η*_*i*_) and those of interacting species (*η*_*j*_), introducing cross-species memory effects absent from Equation 6. For tractability and parsimony, we leave these extensions for future work. Whether our analytical results, particularly the effects of *η* on stability and coexistence, generalise across alternative formulations remains an open question.

Second, the life cycle of *Tribolium* beetles in our experiment was constrained to have non-overlapping generations. However, the retention of soiled flour blurs this distinction. Although individuals from different generations never co-occur, the retention of conditioned flour creates a form of ecological inheritance (Odling-Smee et al., 1996) that allows individuals across generations to interact through the shared (inherited) environment. In this sense, our design occupies an intermediate position between traditional overlapping- and non-overlapping-generation experiments, where the medium is completely replaced each generation (e.g., Hufbauer et al., 2015; Melbourne & Hastings, 2008; Olazcuaga et al., 2026). This raises an intriguing question. If ecological inheritance allows interactions to extend across generations even in the absence of demographic overlap, are there qualitative differences between direct intergenerational interactions mediated by age structure and indirect, trans-generational, interactions mediated through persistent environmental modification? In *Tribolium*, for instance, direct egg cannibalism by overlapping adults and indirect suppression of oviposition through conditioned flour both reduce egg numbers, yet their cascading effects on population dynamics may differ. Beyond these demographic consequences, trans-generational interactions mediated by the inherited environment may also carry evolutionary implications. While such effects have been largely examined theoretically in the context of social evolution (Lehmann, 2007; Lehmann, 2008), our results suggest that *Tribolium* beetles may be an applicable empirical system to test these ideas.

Lastly, our results bear on the distinction between the establishment and persistence components of the niche (Holt, 2009; Holt, 2025). The establishment niche is the set of conditions under which a species can increase when rare, the basis of the widely used invasion criterion (Grainger et al., 2019), whereas the persistence niche is the set of conditions under which an already established population can maintain itself (Holt, 2009). Although these two components can correlate, it is possible that a species that can invade may still fail to persist, and a species that cannot invade may persist once abundant. Strong Allee effects are the familiar example of the latter case, where a negative growth rate when rare prevents invasion yet a population started above a threshold density remains viable (Holt, 2009; Koffel et al., 2021). The former case occurs when resource renewal lags consumption, such that a consumer population can overshoot its carrying capacity and exhibit periods of negative growth rates, and in the extreme, cause populations to collapse through niche destruction (Holt, 2009; Koffel et al., 2021) (Fig. 1C). Ecological memory is another example in which mismatches between the establishment and persistence niche can emerge. For example, ecological memory generates spiral transients with windows of negative growth even when growth is positive when rare (Fig. 1C). In this way, *η* behaves like the inverse of a resource renewal rate. When 0 ≤ *η* < 1 the crowding state *C* settles to a unique equilibrium (Equations 4.3–4.4) and the population persists, whereas at *η* = 1 the legacy accumulates without bound and the population collapses, the memory analogue of niche destruction (Fig. 1C). However, all these cases are based on deterministic systems, which treat persistence as binary. In finite populations, however, stochasticity eventually drives species to extinction, making persistence a matter of degree (Holt, 2025). Here memory is particularly interesting, because by rescaling equilibrium density without altering feasibility (Equation 6) it offers an additional pathway through which drift may shape the coexistence times between competing species. Whether ecological memory ultimately shortens or extends persistence, however, remains unclear because it acts on two determinants of stochastic extinction risk in opposite directions. By lowering equilibrium density, higher *η* increases the influence of demographic stochasticity, hastening extinction. Conversely, by raising the threshold for sustained oscillations, *η* may buffer populations against extinction by preventing oscillations that drive abundances to low levels. The net effect on extinction time is therefore ambiguous and likely depends on the parameter regime. Addressing this question will likely require embedding ecological memory within a stochastic framework.

## Conclusion

Historical dependence is widely regarded as a characteristic feature of living systems (Beatty & Desjardins, 2009; Goldenfeld & Woese, 2011), and yet classic multi-species population dynamic models largely ignore this, assuming populations respond only to current conditions. Here we introduce a tractable model that explicitly accounts for the carry-over of modified environmental states between generations and demonstrate its relevance with experimental data. We show that ecological memory qualitatively alters transient dynamics and stability, and that ignoring it biases demographic estimates, which generate inaccurate predictions of community assembly outcomes. We conclude that ecological memory may be more prevalent than commonly appreciated, and that the *η*-Ricker offers a tractable means of quantifying it from data.

## Appendix A: Stability analysis

*Equations, tables, and figures in this appendix are numbered with an “A” prefix. Cross-references without the prefix (e*.*g*., *Equations 3.1–3.4, Equation 6) refer to the main text*.

The goal of this analysis is to examine how ecological memory *η* influences the stability of the feasible equilibrium 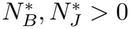. Accordingly, we restrict our analysis to the region of parameter space that permits a feasible equilibrium where both species densities are positive, and ask how variation within this region affects its stability. To do so, we linearise the system about the equilibrium and examine how the eigenvalues of the resulting Jacobian change with model parameters.

The Jacobian of the two-species, two-crowding-state model is a 4 × 4 matrix whose characteristic polynomial is quartic. Although the quartic can, in principle, be solved analytically, the resulting expressions can be algebraically dense and may provide little biological insight. Instead, we proceed in three steps. First, we derive the general Jacobian and its characteristic polynomial and evaluate the two boundaries at which stability is lost (Sections A1–A3). Second, we show that assuming symmetric parameters allows the Jacobian to be block-diagonalised and the quartic characteristic polynomial to be factored into two quadratics (Section A3a). This yields a closed-form expression for the stability criterion and reveals how ecological memory alters the onset of period-doubling instability, as presented in the main text. Lastly, we return to the full quartic and numerically evaluate its roots under asymmetric parameter combinations to determine whether the stabilising effect of ecological memory holds without the symmetry assumption (Section A3b).

### A1. General Jacobian

The two-species, two-crowding-state *η*-Ricker model of Equations 3.1–3.4 can be written compactly as **x**_*t*+1_ = **F**(**x**_*t*_), where **x**_*t*_ = (*N*_*B*_(*t*), *N*_*J*_ (*t*), *C*_*B*_(*t*), *C*_*J*_ (*t*))^⊤^ is the state vector at time *t* and 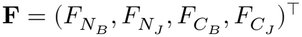 collects the four update maps defined by Equations 3.1–3.4. Because crowding accumulates across generations, the state tracks the current densities together with the crowding each species carries forward. Within the map, the crowding terms update as *C*_*i*_(*t* + 1) = *N*_*i*_(*t* + 1) + *η*_*i*_*C*_*i*_(*t*), the one-step-forward form of Equations 3.3–3.4. The local stability of a feasible equilibrium **x**^*^ is governed by the Jacobian evaluated at **x**^*^, 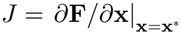. Evaluating the partial derivatives at equilibrium gives

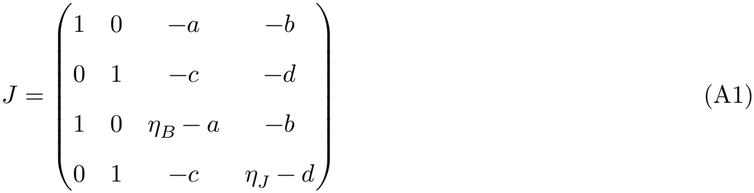

where

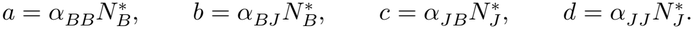

The characteristic polynomial is therefore

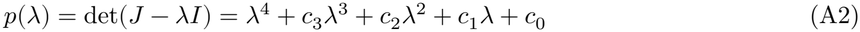

where the coefficients *c*_*i*_ are

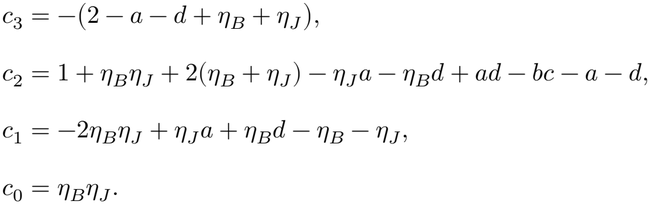

The local stability of the feasible equilibrium is determined by the eigenvalues of the Jacobian. For a discrete-time system, the equilibrium is locally stable when all eigenvalues lie strictly inside the unit circle of the complex plane, that is −1 < *λ* < 1 for real eigenvalues and |*λ*| < 1 for complex ones. When this condition fails, there are three generic routes by which the equilibrium loses stability, each marked by an eigenvalue reaching the unit circle in a different way (Table A1).

**Table A1.** The three generic ways the feasible equilibrium can lose stability, classified by how an eigenvalue reaches the unit circle.

| Case | Boundary | Bifurcation | Ecological consequence | Section |
|---|---|---|---|---|
| (i) | real, *λ* = 1 | exchange of stability | loss of coexistence, priority effects | A2 |
| (ii) | real, *λ* = −1 | period-doubling (flip) | sustained oscillations | A3, A3a |
| (iii) | complex pair, \|*λ*\| = 1 | Neimark–Sacker | quasi-periodic cycling | A3a, A3b |

Cases (i) and (ii) are each reached by a single real eigenvalue at *λ* = ±1, so their boundaries can be located without solving the quartic, simply by evaluating the characteristic polynomial (Equation A2) at *λ* = 1 (Section A2) and *λ* = −1 (Section A3). Case (iii), a complex-conjugate pair leaving the unit circle, does not arise in this model. We show this analytically under symmetry, where any complex pair has magnitude 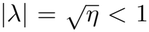 (Section A3a), and numerically under asymmetry (Section A3b). We therefore focus on the two real boundaries.

### A2. At λ = 1

Substituting *λ* = 1 into Equation A2 gives

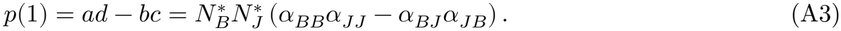

An eigenvalue reaches *λ* = 1 where *p*(1) = 0. Because 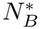 and 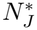 are positive, Equation A3 vanishes only when *α*_*BB*_*α*_*JJ*_ = *α*_*BJ*_ *α*_*JB*_, that is, when the product of the two intraspecific effects equals the product of the two interspecific effects. This is the well-known boundary separating stable coexistence from priority effects, where the long-term outcome depends on initial conditions (Case, 2000; Ke & Letten, 2018). Because a feasible equilibrium implies positive densities, the sign of Equation A3 depends strictly on the relative strengths of intra- and interspecific competition, *α*_*BB*_*α*_*JJ*_ − *α*_*BJ*_ *α*_*JB*_, so the location of this boundary is independent of the intrinsic growth rates *r*_*i*_ and the ecological memory parameters *η*_*i*_. Thus, ecological memory does not shift the *λ* = 1 stability boundary associated with the loss of stable coexistence and the emergence of priority effects. In the following sections, we show that ecological memory instead affects the conditions for instability leading to sustained oscillations through a period-doubling bifurcation.

### A3. At λ = −1

Following the same procedure, substituting *λ* = −1 into Equation A2 yields

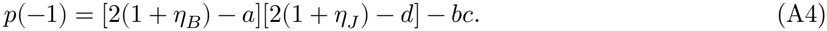

Unlike Equation A3, the period-doubling boundary *p*(−1) = 0 remains coupled to the equilibrium through the quantities *a, b, c, d, η*_*B*_, and *η*_*J*_. Consequently, Equation A4 cannot be neatly reduced to an explicit stability threshold in terms of the ecological memory parameters. Moreover, unlike *p*(1), *p*(−1) need not be monotonic and can change sign more than once, so multiple period-doubling crossings are possible. We do not resolve these crossings analytically. Instead, we obtain an explicit threshold under the symmetric reduction (Section A3a) and verify numerically, across asymmetric parameter sets, that the first loss of stability is a period-doubling bifurcation near this threshold (Section A3b).

#### A3a. Symmetric parameters

To obtain a tractable stability criterion, we consider the symmetric case where *r*_*B*_ = *r*_*J*_ = *r, η*_*B*_ = *η*_*J*_ = *η, α*_*BB*_ = *α*_*JJ*_ = *α*, and *α*_*BJ*_ = *α*_*JB*_ = *β*, which implies 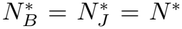 and therefore *a* = *d* = *x* and *b* = *c* = *y*. Under these assumptions, the Jacobian is invariant under exchange of the two species. Consequently, expressing the dynamics in terms of the sum (*N*_+_, *C*_+_) and difference (*N*_−_, *C*_−_) variables,

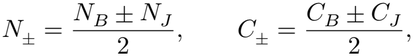

block-diagonalises the original 4 × 4 Jacobian (Equation A1) into two independent 2 × 2 systems. Ordering the transformed state as (*N*_+_, *C*_+_, *N*_−_, *C*_−_), the Jacobian becomes

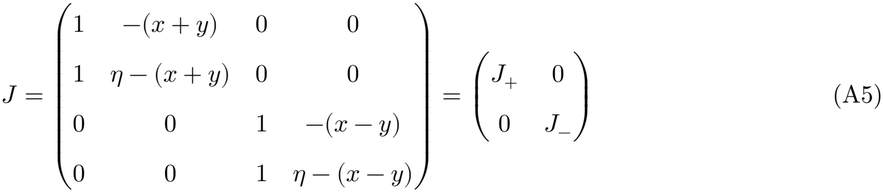

where

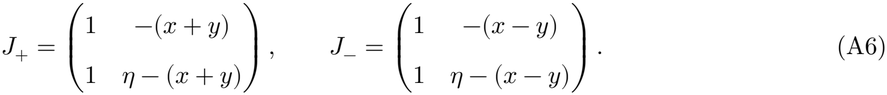

Because the transformed Jacobian (Equation A5) is block diagonal, its determinant is the product of the determinants of the two blocks. The quartic characteristic polynomial therefore factors into the product of the two blocks’ characteristic quadratic polynomials, *p*(*λ*) = det(*J*_+_ −*λI*) det(*J*_−_ −*λI*) = *p*_+_(*λ*) *p*_−_(*λ*), where

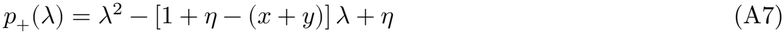

and

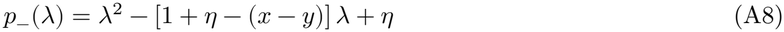

correspond to the sum (+) and difference (−) blocks, respectively. Setting *λ* = −1, substituting *x* = *αN*^*^ and *y* = *βN*^*^, and using the equilibrium solution *N*^*^ = *r*(1 − *η*)/(*α* + *β*) from Equation 6 yields the period-doubling thresholds in terms of *r*,

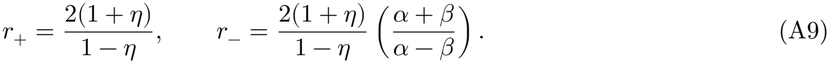

The threshold *r*_+_ is the one we reported in the main text. Notice that *r*_−_ differs from *r*_+_ by the factor (*α*+*β*)/(*α*−*β*). Under the coexistence condition *α* > *β*, this factor exceeds one, which implies *r*_+_ < *r*_−_. Thus, the sum (+) variable loses stability first, and *r*_+_ determines the onset of oscillatory dynamics. Conversely, when *α* < *β*, the coexistence equilibrium has already lost stability through the *λ* = 1 boundary (Equation A3), corresponding to the emergence of priority effects. In this case, the period-doubling threshold *r*_−_ is no longer biologically relevant.

The block structure also governs how the equilibrium is approached within the stable regime. Each block has determinant det *J*_±_ = *η*, so its eigenvalues solve *λ*^2^ −*T*_±_*λ* +*η* = 0, where *T*_±_ is the trace of the corresponding block,

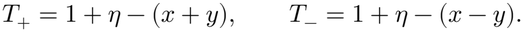

A block has complex eigenvalues when 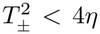, in which case they form a conjugate pair of magnitude 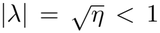. Ecological memory can therefore make the approach to equilibrium oscillatory, a spiral, without destabilising it. Because 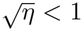 for all admissible memory, a complex pair never reaches the unit circle, which excludes crossing the stability threshold in the complex plane (case (iii) of Table A1) under symmetry. Substituting *x* + *y* = *r*(1 − *η*) and *x* − *y* = *r*(1 − *η*)(*α* − *β*)/(*α* + *β*), the condition 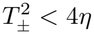 sets the memory values for which each block cycles,

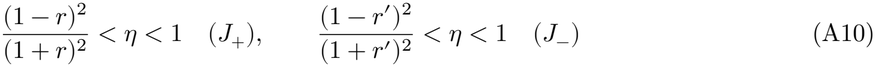

where *r*^′^ = *r*(*α* − *β*)/(*α* + *β*). The difference block *J*_−_ takes the same form as *J*_+_ but with *r* replaced by *r*^′^. In both cases the complex pair has magnitude 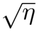, matching the spiral transient decay rate reported in the main text.

#### A3b. Asymmetric parameters

The stability criterion derived above relies on assuming symmetric parameters. To determine whether the stabilising effect of ecological memory holds more generally, we numerically analysed the full Jacobian (Equation A1) after relaxing the symmetry assumptions. Specifically, each parameter was perturbed around its symmetric value by a fraction *δ*,

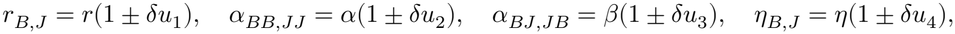

where each *u*_*i*_ was independently drawn from a uniform distribution on [−1, 1]. This construction preserves the mean value of each parameter pair while allowing the magnitude of asymmetry to be controlled by *δ*. For each parameterisation, we numerically computed the positive equilibrium and evaluated the eigenvalues of the full 4 × 4 Jacobian. The intrinsic growth rates were then increased proportionally until the spectral radius of the Jacobian first reached one, max_*i*_ |*λ*_*i*_| = 1, which defines the onset of local instability. The resulting critical growth rate was compared with the analytical prediction obtained under symmetry, 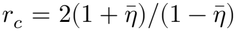, where 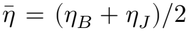 is the mean ecological memory parameter. This procedure was repeated across a range of asymmetry magnitudes (*δ* = 0.1, 0.25, and 0.5) and memory values to assess the robustness of the analytical prediction to departures from symmetry.

Simulations show that the stabilising effect of ecological memory persists under asymmetric parameter sets. Specifically, the symmetric threshold prediction closely matches the numerical estimates (Fig. A1A), although it increasingly overestimates the threshold as the degree of asymmetry increases (Fig. A1B). In every retained parameter set the eigenvalue reaching the unit circle was real and negative, confirming that the instability remains a period-doubling bifurcation rather than some other route to instability.

**Figure A1.**
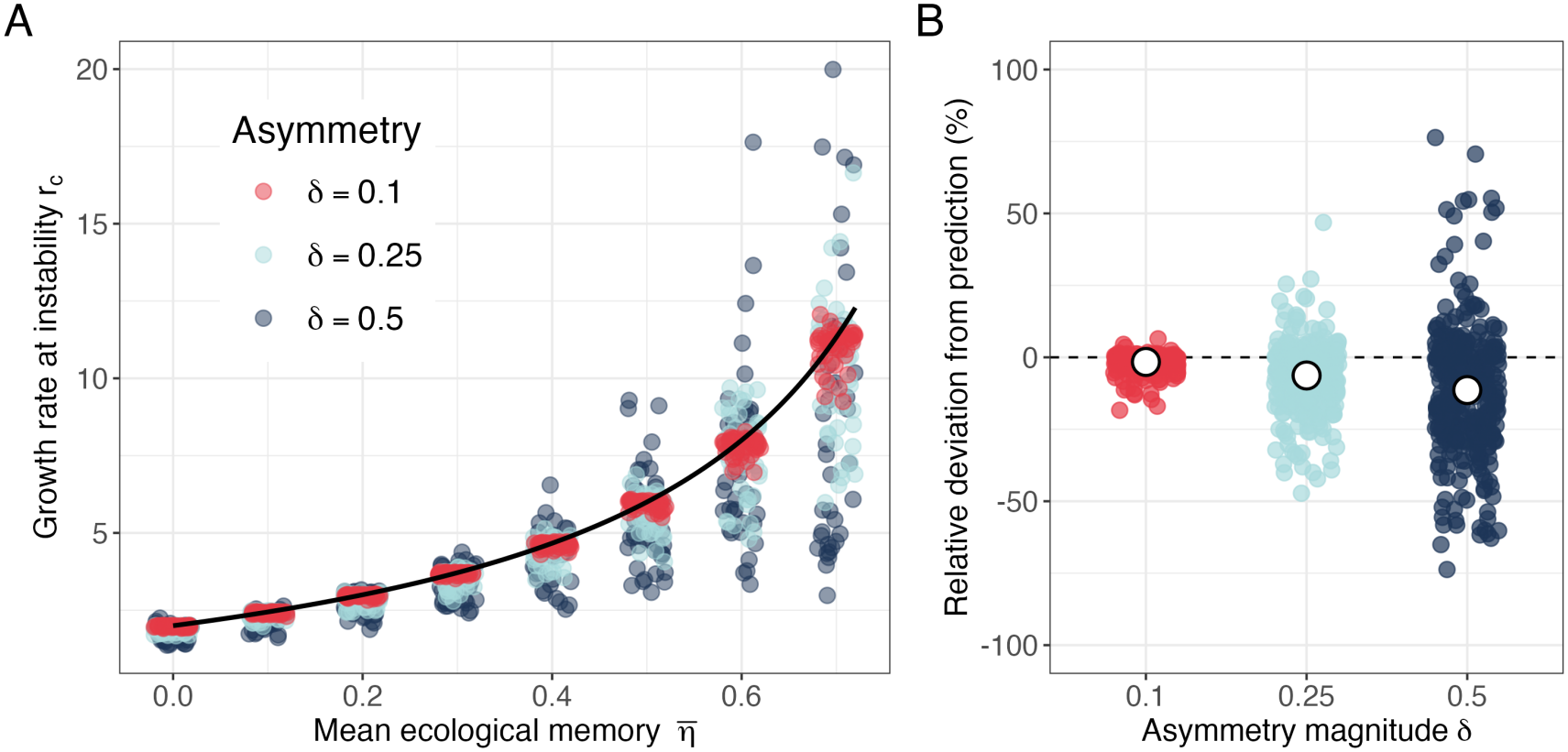
The symmetric prediction survives the loss of symmetry. (A) Period-doubling threshold against mean memory. The black line is the symmetric closed form 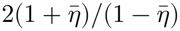; points are numerical thresholds for parameter sets perturbed away from symmetry by a fraction *δ* (colour). (B) Percentage deviation of the numerical threshold from the symmetric prediction, by asymmetry magnitude. The deviation becomes increasingly negative as symmetry breaks, so the symmetric formula slightly overestimates the true threshold. White markers (black outline) are the means.

## Literature Cited

Adler, P. B., Detto, M., Ellner, S. P., Gibbs, T. L., Gold, Z. J., Leonard, S. J., Levine, J. I., Schiffer, A. E., Song, C., Stemkovski, M., Vahsen, M. L., & Levine, J. M. (2026). What have we learned from empirical applications of modern coexistence theory? Ecology Letters, 29(6), e70404. 10.1111/ele.70404

Arnaud, L., Lognay, G., Verscheure, M., Leenaers, L., Gaspar, C., & Haubruge, E. (2002). Is dimethyldecanal a common aggregation pheromone of tribolium flour beetles? Journal of Chemical Ecology, 28(3), 523–532. 10.1023/A:1014587927784

Beatty, J., & Desjardins, E. C. (2009). Natural selection and history. Biology & Philosophy, 24(2), 231–246. 10.1007/s10539-008-9149-3

Beckage, B., Platt, W. J., Gross, L. J., null, null, & null, null. (2009). Vegetation, fire, and feedbacks: A disturbance-mediated model of savannas. The American Naturalist, 174(6), 805–818. 10.1086/648458

Bever, J. D. (1994). Feedback between plants and their soil communities in an old field community. Ecology, 75(7), 1965–1977. 10.2307/1941601

Bever, J. D., Westover, K. M., & Antonovics, J. (1997). Incorporating the soil community into plant population dynamics: The utility of the feedback approach. Journal of Ecology, 85(5), 561–573. 10.2307/2960528

Boake, C. R. B., & Wade, M. J. (1984). Populations of the red flour beetle tribolium castaneum (coleoptera: Tenebrionidae) differ in their sensitivity to aggregation pheromones. Environmental Entomology, 13(5), 1182–1185. 10.1093/ee/13.5.1182

Bullock, M., Legault, G., & Melbourne, B. A. (2020). Interspecific chemical competition between tribolium castaneum and tribolium confusum (Coleoptera: Tenebrionidae) reduces fecundity and hastens development time. Annals of the Entomological Society of America, 113(3), 216–222. 10.1093/aesa/saaa001

Case, T. J. (2000). An illustrated guide to theoretical ecology. Oxford University Press.

Chapman, R. N. (1928). The quantitative analysis of environmental factors. Ecology, 9(2), 111–122. 10.2307/1929348

Chesson, P. (2000). Mechanisms of maintenance of species diversity. Annual Review of Ecology and Systematics, 31, 343–366.

Chesson, P., & Kuang, J. J. (2008). The interaction between predation and competition. Nature, 456(7219), 235–238. 10.1038/nature07248

Costantino, R. F., Desharnais, R. A., Cushing, J. M., & Dennis, B. (1997). Chaotic dynamics in an insect population. Science, 275, 389–391.

Dallas, T., Melbourne, B. A., & Hastings, A. (2019). When can competition and dispersal lead to checker-board distributions? Journal of Animal Ecology, 88(2), 269–276. 10.1111/1365-2656.12913

Dallas, T., Melbourne, B. A., Legault, G., & Hastings, A. (2021). Initial abundance and stochasticity influence competitive outcome in communities. Journal of Animal Ecology, 90(7), 1691–1700. 10.1111/1365-2656.13485

Dallas, T., Melbourne, B., & Hastings, A. (2020). Community context and dispersal stochasticity drive variation in spatial spread. Journal of Animal Ecology, 89(11), 2657–2664. 10.1111/1365-2656.13331

Duehl, A. J., Arbogast, R. T., & Teal, P. E. A. (2011). Density-related volatile emissions and responses in the red flour beetle, tribolium castaneum. Journal of Chemical Ecology, 37 (5), 525–532. 10.1007/s10886-011-9942-3

Fedina, T. Y., & Lewis, S. M. (2008). An integrative view of sexual selection in Tribolium flour beetles. Biological Reviews, 83(2), 151–171. 10.1111/j.1469-185X.2008.00037.x

Flinn, P. W., & Campbell, J. F. (2012). Effects of flour conditioning on cannibalism of t. Castaneum eggs and pupae. Environmental Entomology, 41(6), 1501–1504. 10.1603/EN12222

Gabry, J., Češnovar, R., & Johnson, A. (2022). Cmdstanr: R interface to CmdStan. https://mc-stan.org/cmdstanr/

Gause, G. F. (1934). The struggle for existence. Williams; Wilkins.

Goldenfeld, N., & Woese, C. (2011). Life is Physics: Evolution as a Collective Phenomenon Far From Equilibrium. Annual Review of Condensed Matter Physics, 2(1), 375–399. 10.1146/annurev-conmatphys-062910-140509

Graham, J. L., Staudt, M., Buatois, B., & Caro, S. P. (2024). Developing Oak Buds Produce Volatile Emissions in Response to Herbivory by Freshly Hatched Caterpillars. Journal of Chemical Ecology, 50(9), 503–514. 10.1007/s10886-024-01520-y

Grainger, T. N., Levine, J. M., & Gilbert, B. (2019). The invasion criterion: A common currency for ecological research. Trends in Ecology & Evolution, 34(10), 925–935. 10.1016/j.tree.2019.05.007

Holt, R. D. (2009). Bringing the hutchinsonian niche into the 21st century: Ecological and evolutionary perspectives. Proceedings of the National Academy of Sciences, 106(supplement_2), 19659–19665. 10.1073/pnas.0905137106

Holt, R. D. (2025). Reflections on an essential but elusive ecological metaphor: The Hutchinsonian niche. EcoEvoRxiv. https://ecoevorxiv.org/repository/view/10546/

Hufbauer, R. A., Szűcs, M., Kasyon, E., Youngberg, C., Koontz, M. J., Richards, C., Tuff, T., & Melbourne, B. A. (2015). Three types of rescue can avert extinction in a changing environment. Proceedings of the National Academy of Sciences, 112(33), 10557–10562. 10.1073/pnas.1504732112

Hughes, A. L. (1982). Attraction of adult tribolium confusum to flour conditioned by male conspecifics. Behavioural Processes, 7 (3), 247–253. 10.1016/0376-6357(82)90039-0

Hutchinson, G. E. (1948). Circular causal systems in ecology. Annals of the New York Academy of Sciences, 50, 221–246.

Innes, -G. A. A., McManus, L. C., Lester, E., Ong, T. W., Cook, M. A., Rahnke, S. A., Brett, P. J., Tokoyoda, A., Watson, D., & Madin, E. M. P. (2025). Herbivory and temperature mediate coral reef halo dynamics. The American Naturalist, 206(6), 479–492. 10.1086/738015

Johnson, E. C., Dallas, T., & Hastings, A. (2024). Determinism vs. Stochasticity in competitive flour beetle communities. arXiv. 10.48550/arXiv.2409.05317

Joop, G., Roth, O., Schmid-Hempel, P., & Kurtz, J. (2014). Experimental evolution of external immune defences in the red flour beetle. Journal of Evolutionary Biology, 27 (8), 1562–1571. 10.1111/jeb.12406

Ke, P.-J., Kandlikar, G. S., Ou, S. X., Hsu, G.-C., Wan, J., & Krishnadas, M. (2025). Time will tell: The temporal and demographic contexts of plant–soil microbe interactions. Ecological Monographs, 95(3), e70032. 10.1002/ecm.70032

Ke, P.-J., & Letten, A. (2018). Coexistence theory and the frequency-dependence of priority effects. Nature Ecology & Evolution, 2(11), 1691–1695. 10.1038/s41559-018-0679-z

Ke, P.-J., & Wan, J. (2020). Effects of soil microbes on plant competition: A perspective from modern coexistence theory. Ecological Monographs, 90(1), e01391. 10.1002/ecm.1391

Ke, P.-J., Zee, P. C., & Fukami, T. (2021). Dynamic plantsoil microbe interactions: the neglected effect of soil conditioning time. New Phytologist, 231(4), 1546–1558. 10.1111/nph.17420

Khalighi, M., Sommeria-Klein, G., Gonze, D., Faust, K., & Lahti, L. (2022). Quantifying the impact of ecological memory on the dynamics of interacting communities. PLOS Computational Biology, 18(6), e1009396. 10.1371/journal.pcbi.1009396

Koffel, T., Daufresne, T., & Klausmeier, C. A. (2021). From competition to facilitation and mutualism: A general theory of the niche. Ecological Monographs, 91(3), e01458. 10.1002/ecm.1458

Lehmann, L. (2007). The evolution of trans-generational altruism: Kin selection meets niche construction. Journal of Evolutionary Biology, 20(1), 181–189. 10.1111/j.1420-9101.2006.01202.x

Lehmann, L. (2008). The adaptive dynamics of niche constructing traits in spatially subdivided populations: Evolving posthumous extended phenotypes. Evolution, 62(3), 549–566. 10.1111/j.1558-5646.2007.00291.x

Luís, R., Elaydi, S., & Oliveira, H. (2011). Stability of a Ricker-type competition model and the competitive exclusion principle. Journal of Biological Dynamics, 5(6), 636–660. 10.1080/17513758.2011.581764

MacArthur, R. (1970). Species packing and competitive equilibrium for many species. Theoretical Population Biology, 1(1), 1–11. 10.1016/0040-5809(70)90039-0

May, R. M. (1973). Time-delay versus stability in population models with two and three trophic levels. Ecology, 54(2), 315–325. 10.2307/1934339

May, R. M. (1974). Biological populations with nonoverlapping generations: Stable points, stable cycles, and chaos. Science, 186(4164), 645–647. 10.1126/science.186.4164.645

May, R. M., & Oster, G. F. (1976). Bifurcations and dynamic complexity in simple ecological models. The American Naturalist, 110(974), 573–599. 10.1086/283092

Melbourne, B. A., & Hastings, A. (2008). Extinction risk depends strongly on factors contributing to stochasticity. Nature, 454(7200), 100–103. 10.1038/nature06922

Meszéna, G., Gyllenberg, M., Pásztor, L., & Metz, J. A. J. (2006). Competitive exclusion and limiting similarity: A unified theory. Theoretical Population Biology, 69(1), 68–87. 10.1016/j.tpb.2005.07.001

Odling-Smee, F. J., Laland, K. N., & Feldman, M. W. (1996). Niche construction. The American Naturalist, 147 (4), 641–648. 10.1086/285880

Ogle, K., Barber, J. J., Barron-Gafford, G. A., Bentley, L. P., Young, J. M., Huxman, T. E., Loik, M. E., & Tissue, D. T. (2015). Quantifying ecological memory in plant and ecosystem processes. Ecology Letters, 18(3), 221–235. 10.1111/ele.12399

Olazcuaga, L., Melbourne, B. A., Nordstrom, S. W., & Hufbauer, R. A. (2026). Density dependence during evolutionary rescue increases extinction risk but does not prevent adaptation. Ecology Letters, 29(1), e70312. 10.1111/ele.70312

Park, T. (1935). Studies in population physiology. IV. Some physiological effects of conditioned flour upon tribolium confusum Duval and its populations. Physiological Zoology, 8(1), 91–115.

Park, T. (1948). Experimental studies of interspecies competition: I. Competition between populations of the flour beetles tribolium confusum Duval and tribolium castaneum Herbst. Ecological Monographs, 18(2), 265–307.

Park, T. (1954). Experimental studies of interspecies competition: II. Temperature, humidity, and competition in two species of tribolium. Physiological Zoology, 27 (3), 177–238.

Park, T., Mertz, D. B., Grodzinski, W., & Prus, T. (1965). Cannibalistic predation in populations of flour beetles. Physiological Zoology, 38(3), 289–321.

Peterson, G. D. (2002). Contagious disturbance, ecological memory, and the emergence of landscape pattern. Ecosystems, 5(4), 329–338. 10.1007/s10021-001-0077-1

Pointer, M. D., Gage, M. J. G., & Spurgin, L. G. (2021). Tribolium beetles as a model system in evolution and ecology. Heredity, 126(6), 869–883. 10.1038/s41437-021-00420-1

Ricker, W. E. (1954). Stock and recruitment. Journal of the Fisheries Research Board of Canada, 11(5), 559–623.

Sakarchi, J., & Germain, R. M. (2024). MacArthur’s consumer-resource model: A rosetta stone for competitive interactions. The American Naturalist, 000–000. 10.1086/733516

Sokoloff, A. (1972). The biology of tribolium: With special emphasis on genetic aspects. Clarendon Press.

Sonleitner, F. J. (1961). Factors affecting egg cannibalism and fecundity in populations of adult tribolium castaneum Herbst. Physiological Zoology, 34(3), 233–255.

Stan Development Team. (2023). Stan modeling language users guide and reference manual, version 2.33. https://mc-stan.org

Stone, L. (1993). Period-doubling reversals and chaos in simple ecological models. Nature, 365(6447), 617–620. 10.1038/365617a0

Strogatz, S. H. (2014). Nonlinear dynamics and chaos: With applications to physics, biology, chemistry, and engineering. Westview Press. http://ebookcentral.proquest.com/lib/ubc/detail.action?docID=1181622

Sultan, S. E. (2015). Organism and environment: Ecological development, niche construction, and adaptation. Oxford University Press.

Turchin, P. (1990). Rarity of density dependence or population regulation with lags? Nature, 344, 660–663.

Vehtari, A., Gelman, A., & Gabry, J. (2017). Practical Bayesian model evaluation using leave-one-out cross-validation and WAIC. Statistics and Computing, 27 (5), 1413–1432.

Wan, J., Ke, P.-J., Hordijk, I., Bialic-Murphy, L., & Crowther, T. W. (2025). Functional coexistence theory: Identifying mechanisms linking biodiversity and ecosystem function. Ecological Monographs, 95(3), e70033. 10.1002/ecm.70033

Yamamichi, M., Gibbs, T., & Levine, J. M. (2022). Integrating eco-evolutionary dynamics and modern coexistence theory. Ecology Letters, 25(10), 2091–2106. 10.1111/ele.14078

