## Supplementary files for "Ecological memory generates transient dynamics that bias empirical estimates of demographic parameters"

### Supplementary figures for
### Ecological memory generates transient dynamics that bias empirical estimates of demographic parameters

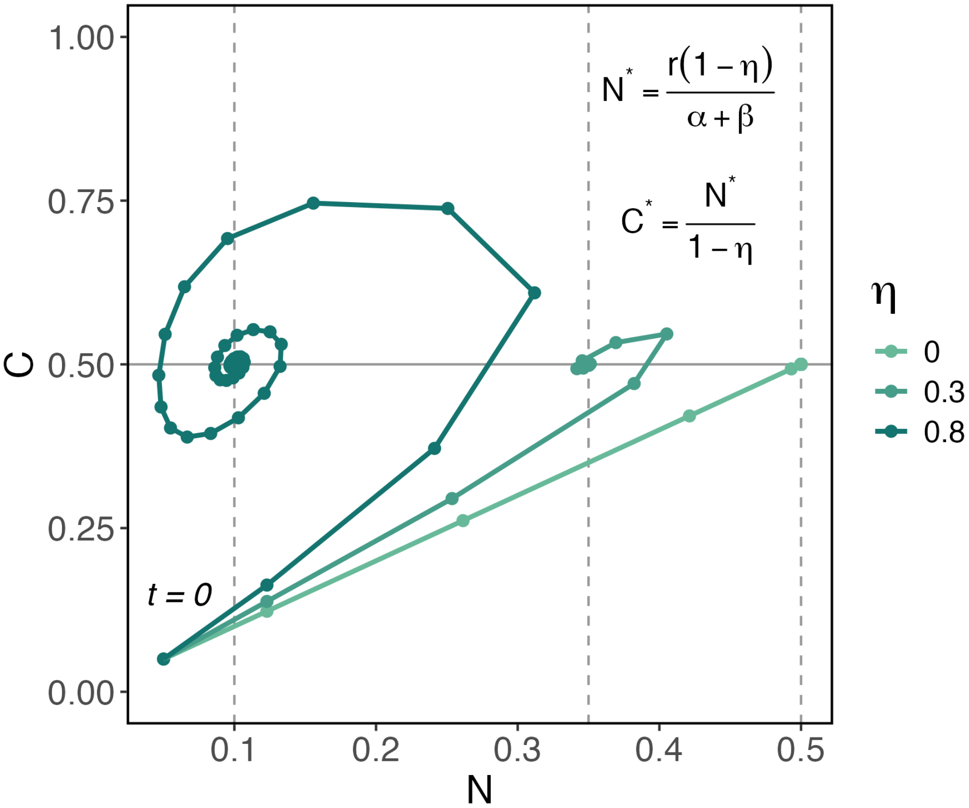


**Figure S1. Model simulations in N-C space with varying levels of $\eta$.** Each series is a simulated time-series of the $\eta$-Ricker model with a different value of $\eta$ plotted on the density $N$ and crowding state $C$ axes. When $\eta > 0$, the dynamics exhibit a spiral trajectory that converges to the equilibrium. Vertical and horizontal lines indicate the equilibrium values of $N$ and $C$ respectively. All other parameter values: $r = \alpha = \beta = 1$.

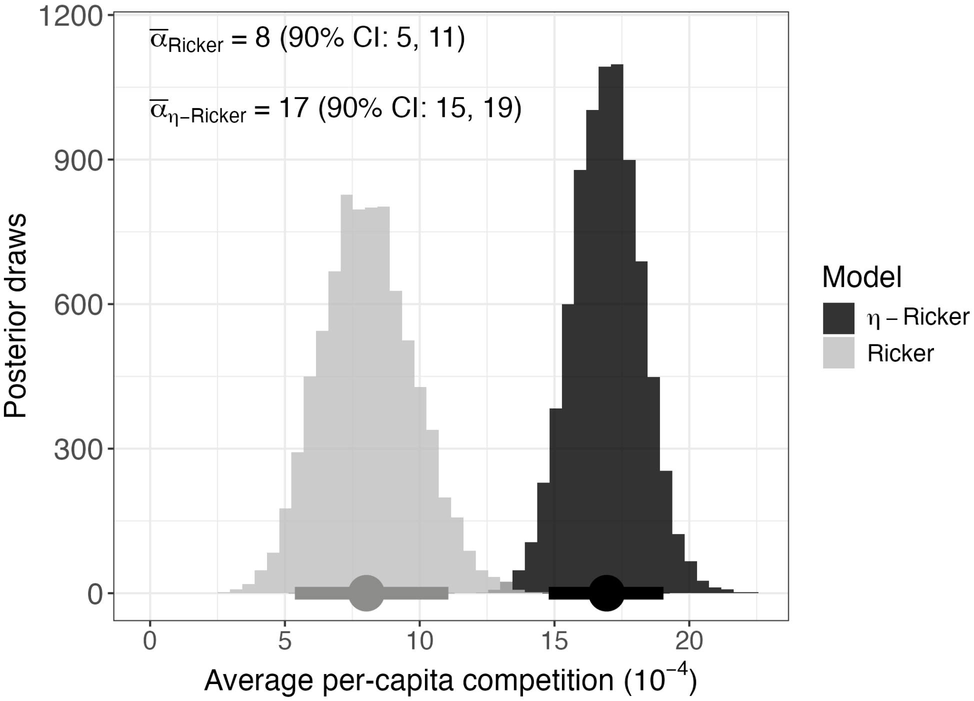


**Figure S2. Model estimates of average per-capita competitive effects.** Histogram shows the posterior distribution of average per-capita competitive effects for the Ricker (light grey) and $\eta$-Ricker (dark grey) model. Average per-capita competitive effect is computed as the arithmetic mean of all four pairwise competition coefficients within a single posterior draw.

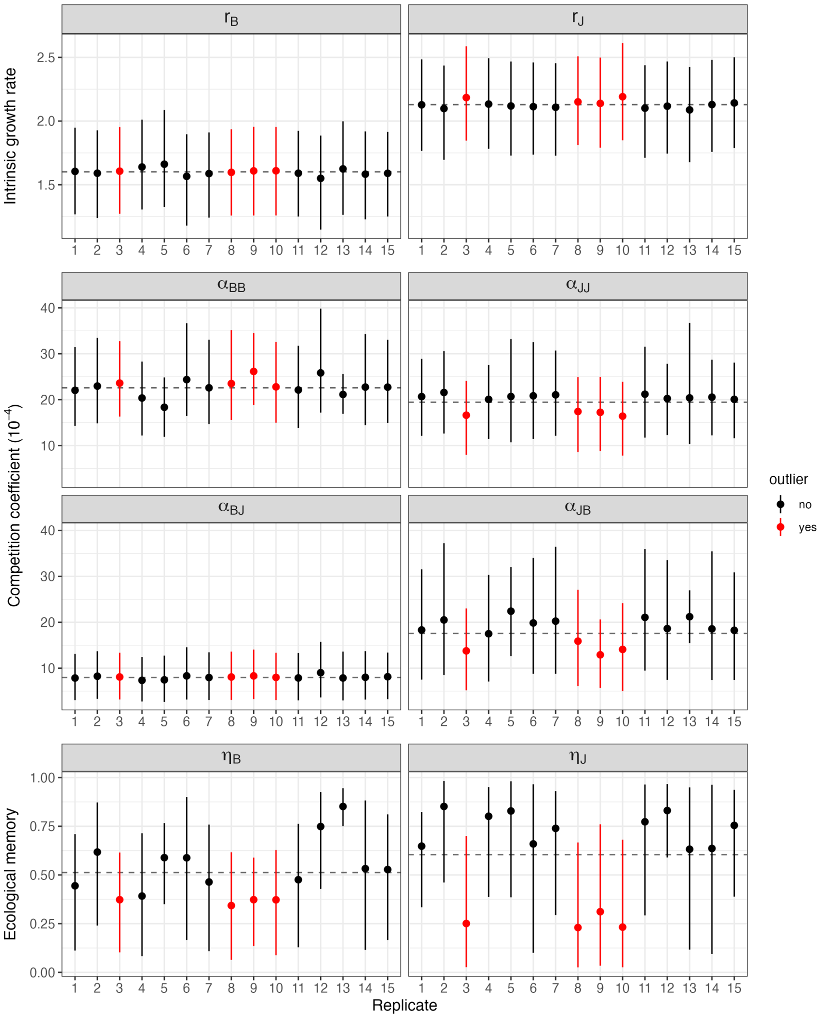


**Figure S3. Replicate-level parameter estimates under the $\eta$-Ricker.** Each point is the posterior median for one replicate, with error bars showing 90% credible intervals, and dashed lines mark the among-replicate median. Panels within a parameter family share a vertical axis so that the two species can be compared directly. The four replicates whose *T. castaneum* (i.e., species J) populations remained at high density throughout the experiment are shown in red. Their estimates are lower than the rest for the coefficients acting on species J and for memory in both species, but every interval overlaps the among-replicate estimate.

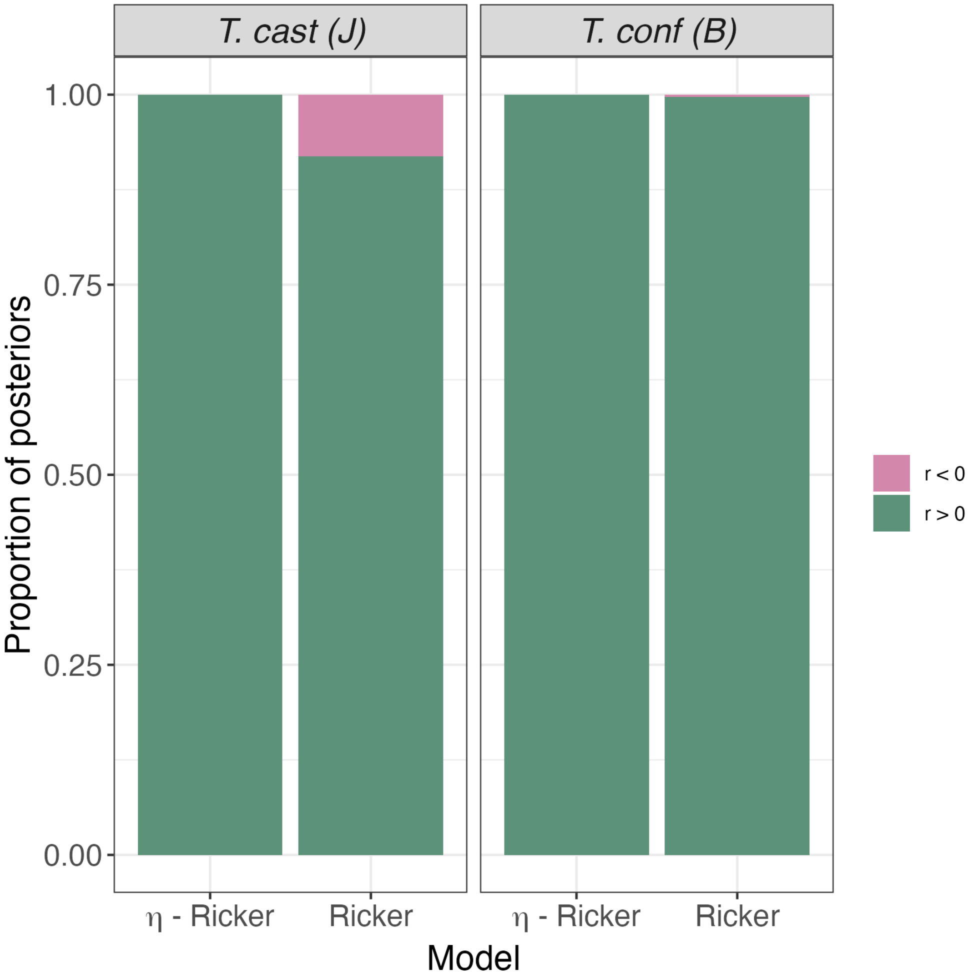


**Figure S4. Posterior sign of the intrinsic growth rates.** Bars give the proportion of posterior draws in which the intrinsic growth rate is positive or negative, by species and fitted model. A negative intrinsic growth rate implies that a species cannot persist even in the absence of its competitor. The classic Ricker places appreciable posterior mass below zero for *T. castaneum*, whereas the $\eta$-Ricker places none for either species.
